# HSFA1-mediated polyprenol accumulation affects thylakoid membrane organization and plant tolerance to prolonged heat stress

**DOI:** 10.64898/2026.12.02.770810

**Authors:** Daniel Buszewicz, Radosław Mazur, Aleksandra Weremczuk, Marta Zajbt-Łuczniewska, Liliana Surmacz, Katarzyna Sosnowska, Renata Welc-Stanowska, Rafał Luchowski, Małgorzata Jemiola-Rzeminska, Anna Kasprowicz-Maluśki, Łukasz Marczak, Paweł Link-Lenczowski, Agnieszka Onysk, Karolina Skorupinska-Tudek, Mariusz Radkiewicz, Hsiang-chin Liu, Yee-yung Charng, Rafał Archacki, Wieslaw I. Gruszecki, Łucja Kowalewska, Ewa Swiezewska

**Affiliations:** Institute of Biochemistry and Biophysics, Polish Academy of Sciences, 02-106 Warsaw, Poland; Department of Plant Biochemistry, Institute of Biochemistry, Faculty of Biology, University of Warsaw, 02-096 Warsaw, Poland; Department of Metabolic Regulation, Institute of Biochemistry, Faculty of Biology, University of Warsaw, 02-096 Warsaw, Poland; Department of Systems Biology, Institute of Experimental Plant Biology and Biotechnology, Faculty of Biology, University of Warsaw, 02-096 Warsaw, Poland; Department of Plant Physiology and Biophysics, Institute of Biological Sciences, Faculty of Biology and Biotechnology, Maria Curie-Sklodowska University, 20-033 Lublin, Poland; Department of Biophysics, Institute of Physics, Maria Curie-Sklodowska University, 20-031 Lublin, Poland; Faculty of Biochemistry, Biophysics and Biotechnology, Jagiellonian University, 30-387 Krakow, Poland; Department of Molecular and Cellular Biology, Faculty of Biology, Adam Mickiewicz University, Poznań, 61-614, Poland; Institute of Bioorganic Chemistry, Polish Academy of Sciences, 61-704 Poznań, Poland; Department of Medical Physiology, Jagiellonian University Medical College, Faculty of Health Sciences, 31-126, Krakow, Poland; Centre for the Development of Therapies for Civilization and Age-Related Diseases, Jagiellonian University Medical College, 31-066, Krakow, Poland; Agricultural Biotechnology Research Center, Academia Sinica, Taiwan 115, ROC; Department of Plant Anatomy and Cytology, Institute of Plant Experimental Biology and Biotechnology, Faculty of Biology, University of Warsaw, 02-096 Warsaw, Poland

## Abstract

Polyprenols are ubiquitous isoprenoid compounds that accumulate in large quantities in plant photosynthetic tissues. In Arabidopsis, the polyprenols Pren-9, -10 and -11 -which are synthesized exclusively by *cis*-prenyltransferase 7 (CPT7) - are localized in plastidial membranes and affect the photosynthetic performance of chloroplasts.

We find that Arabidopsis responds to high temperatures by upregulating the expression of *CPT7* and increasing accumulation of its products, and that these responses are important for plant adaptation to prolonged exposure to moderately high temperatures. Heat-induced changes in polyprenol biosynthesis are mediated by Heat Shock Transcription Factors of the HSFA1 family, the master regulators of heat stress response. We also show that in heat stress plastidial polyprenols are among the major constituents of thylakoid membranes. Disturbances in polyprenol levels modulate chloroplast response to high temperature, visible as changes in the size and number of plastoglobules, altered organization of photosynthetic complexes, disturbed thylakoid membrane fluidity, and photosynthetic performance.

This report comprehensively describes a novel mechanism by which polyprenols affect plant physiology and contribute to thermotolerance diversity.

## Introduction

Polyprenols are lipid molecules composed of linearly assembled isoprene residues (Swiezewska and Danikiewicz, 2005). The enzymes responsible for the biosynthesis of polyprenols are *cis*-prenyltransferases (CPTs), which are ubiquitous in all living organisms. CPTs sequentially add IPP molecules to an allylic prenyl diphosphate starter molecule, generating *cis* double carbon-carbon bonds. The resulting polyisoprenoid chain can range from several isoprene units to thousands in natural rubber. Some plant polyprenols of a species-specific profile tend to accumulate in large quantities in leaves (Surmacz and Swiezewska, 2011), while others are converted into dolichols – essential metabolites involved in protein glycosylation – by saturation of the OH-terminal isoprene residue (Cantagrel et al, 2010; Jozwiak et al, 2015).

In plants, CPTs are encoded by gene families (Surmacz and Swiezewska, 2011; Akhtar et al, 2013) with the Arabidopsis genome containing nine putative *CPT* genes (*CPT1-9*), of which only *CPT1*, *CPT3*, *CPT6* and *CPT7* have been partially characterized. *CPT1* is expressed exclusively in roots and the CPT1 enzyme localizes in the ER and was shown to synthesize a family of long-chain polyprenols, ranging from Pren-19 to Pren-24, that are further reduced to dolichols and affect the development of the root system (Cunillera et al, 2000; Oh et al, 2000; Surowiecki et al, 2019). CPT6 is also a root-specific enzyme and is involved in the biosynthesis of a single, short polyprenol, Pren-7, of unknown biological function (Kera et al, 2012; Surmacz et al, 2014). *CPT3* is expressed in all Arabidopsis tissues and CPT3 protein, localized in the ER, is responsible for synthesis of polyprenols that are reduced to dolichols (Dol-15 to Dol-17, Dol-16 dominating) which serve as cofactors of protein glycosylation (Gawarecka et al, 2022). Finally, CPT7 is a plastidial enzyme utilizing geranylgeranyl diphosphate (GGPP) and IPP to synthesize polyprenols (Pren-9, -10 and -11) that are dominant polyprenol species in Arabidopsis and reside mainly in thylakoid membranes (Akhtar et al, 2017). In contrast to the products of CPT1 and CPT3 which are used predominantly as substrates for dolichol biosynthesis, the CPT7-derived polyprenols remain unsaturated and accumulate in relatively large quantities in photosynthetic tissues. It has been shown in Arabidopsis that plastidial polyprenols affect photosynthetic performance as plants deficient in polyprenol synthesis had decreased steady-state quantum yield of photosystem II (Y(II)) (Akhtar et al, 2017). These plants also displayed a reduced rate of electron transport and decreased photochemical quenching parameter (qL), showing that polyprenol deficiency negatively affects electron transfer from photosystem II (PSII) to the cytochrome *b_6_f* complex. The results of fluorescence anisotropy measurements suggested that polyprenols promote the formation of a more rigid structure of thylakoid membranes although the underlying mechanism has not yet been documented. Therefore, polyprenols might act as regulators of thylakoid membrane dynamics, affecting the diffusion of electron carriers and possibly affecting the organization of chloroplast complexes (Akhtar et al, 2017; Van Gelder et al, 2018). Interestingly, the effects exerted by polyprenols *in planta* were contradictory to those noted *in vitro* for model phospholipid membranes where polyprenols were observed to increase the fluidity and permeability of lipid bilayers (Hartley and Imperiali, 2012, and references therein). Recently, it was also shown that polyprenols might affect the organization of prolamellar bodies in developing Arabidopsis seedlings (Bykowski et al, 2020).

Although our knowledge of the enzymatic activity of CPTs and the biological roles of polyisoprenoid alcohols has significantly increased, the mechanisms regulating the expression of *CPTs* genes remain poorly characterized. At the same time there are several reports showing that expression of *CPTs* and polyisoprenoid accumulation is regulated in response to environmental stimuli (Jozwiak et al, 2013; Jozwiak et al, 2017; Milewska-Hendel et al, 2017). Heat stress is one of the major environmental hazards affecting all living organisms, especially in the context of the ongoing climate changes. Adaptation of plants to high temperature is a complex, multi-level process requiring the concerted action of signaling molecules, transcriptome reprogramming, chaperone-mediated protein stabilization, reactive oxygen species (ROS) detoxification and the synthesis of protective compounds. Heat shock transcription factors (HSFs) of the HSFA1 group are master regulators of the heat stress response, governing a vast network of transcriptional regulators that modulate the expression of a multitude of heat-responsive genes. The Arabidopsis genome encodes four members of the HSFA1 group (HSFA1A, B, D and E) (von Koskull-Döring et al, 2007). All four of them redundantly act as regulators of plant development, and either HSFA1A, HSFA1B or HSFA1D alone can trigger the acclimation to heat stress (Liu et al, 2011; Yoshida et al, 2011). HSFA1s were shown to regulate the expression of multiple genes encoding heat shock proteins (HSPs), detoxification enzymes and many other proteins required for adaptation and survival under high temperature conditions (Yoshida et al, 2011; Liu and Charng, 2013).

The activation of a specific signaling pathway is related to the particular pattern of high-temperature exposure and, as such, to the activation of a particular thermotolerance mechanism. In general, plants exhibit mechanistically distinct types of thermotolerance that differ in their induction requirements and temporal dynamics. Basal thermotolerance (BT) represents the inherent capacity to survive sudden severe heat stress without prior acclimation. Acquired thermotolerance (AT) develops only after pre-exposure to sub-lethal priming temperatures and exists in two temporal forms: short-term AT (SAT) persists for several hours post-acclimation, while long-term AT (LAT) extends beyond 24 hours. Another type of thermotolerance, called thermotolerance to moderately high temperatures (TMHT), is associated with chronic moderate heat stress rather than with acute temperature extremes and does not require pre-exposure to temperature stress (Yeh et al, 2012).

Multiple reports show that high temperatures negatively affect photosynthesis (Hu et al, 2020). Additionally, high temperatures have a profound effect on lipid membranes, increasing their fluidity and permeability (Niu and Xiang, 2018) as well as affecting their composition (Higashi and Saito, 2019; Shiva et al, 2020). Membrane lipids are essential for temperature sensing and heat stress response (Saidi et al, 2010) and, in animals, the interaction of heat shock proteins (HSPs) with specific plasma membrane lipids was suggested to be crucial for HSPs proper function (Escribá et al, 2008).

In this paper we show that *CPT7* expression and polyprenol accumulation are induced by high temperature and that CPT7 is essential for the survival of young plants after prolonged exposure to moderately high temperature. Moreover, we show that polyprenols affect the ultrastructure of thylakoid grana, modulate the organization of photosynthetic complexes and significantly alter the dynamics of non-photochemical quenching (NPQ). In addition, abnormalities in polyprenol levels affect the fluidity of the thylakoid membrane as well as the size and number of plastoglobules. Finally, we provide evidence that heat shock transcription factors of the HSFA1 family are required for the induction of *CPT7* expression and warrant heat-induced accumulation of polyprenols. Taken together, we show that plastidial polyprenols are specialized, environmentally-controlled metabolites that affect the organization of thylakoids and are crucial for plant survival under heat stress conditions. In this study we describe for the first time a long-sought mechanism linking the increased accumulation of polyisoprenoid alcohols with the cellular response to changing environmental conditions. Our results demonstrate that this process is regulated at the transcriptional level and provide new information regarding the physiological significance of polyisoprenoid accumulation in eukaryotic cells.

## Materials and methods

### Plant material and growth conditions

*Arabidopsis thaliana cpt7*, *CPT7-OE*, *aTK* (*hsfa1b,d,e*), *bTK* (*hsfa1a,d,e*), *dTK* (*hsfa1a,b,e*), *eTK* (*hsfa1a,b,d*), *QK* (*hsfa1a,b,d,e*), *35S:HSFA1A-HA* (hemagglutinin tag) and *hsp101* lines have been previously characterized (Hu et al, 2012; Akhtar et al, 2017; Szaker et al, 2019). *cpt7 CPT7-OE* plants were generated analogously to *CPT7-OE* (Akhtar et al, 2017) by recombining the AtCPT7 full-length coding sequence from the pENTR clone with the Imp GWB 602 binary vector, via the Gateway LR Clonase system (Invitrogen) and mobilized into *Agrobacterium tumefaciens* strain GV3101, which was then used to transform Arabidopsis (*cpt7*) according to the floral dip method (Clough and Bent, 1998). Transgenic plants were selected on ½ Murashige and Skoog agar plates supplemented with glufosinate-ammonium (Basta) (50 µM) and verified by PCR. Complemented *cpt7 CPT7-OE* lines were used for the thermotolerance tests.

For experiments performed, unless otherwise specified in the Figure legends, seeds were sown in soil and stratified for 3 days. Plants were then grown in glasshouse with additional light mimicking 16 h photoperiod conditions at 22°C, with 70% humidity and 120-150 µmol m^-2^ s^-1^ light intensity for around 4 weeks. For analysis of the effect of heat stress on gene expression, lipid profile, photosynthetic parameters and chloroplast morphology, plants were heat-treated at 38°C for the indicated time periods and, optionally, recovered at 22°C.

### Thermotolerance tests

For basal (BT) and acquired thermotolerance (AT) -SAT and LAT (short- and long-term, respectively) assays plants were treated as described in (Hu et al, 2012). For TMHT (thermotolerance to moderately high temperatures) assay, Arabidopsis seeds of the indicated lines were sown on the same ½ Murashige and Skoog agar plates containing 0.1% sucrose. 5-day-old seedlings were then transferred to a growth chamber with a temperature of 35°C during 16 h of light (110 µmol m^-2^ s^-1^) and 33°C during 8 h of darkness for 10 days. The seedlings then recovered at 22°C for 8 d before phenotypes were assessed. To determine the survival rate, approximately 25 seeds were sown in the opposite position on each plate to ensure even heating; two plates were analyzed for each experiment, resulting in four replicates. The thermotolerance tests were conducted at least three times and similar results were obtained.

### RT-qPCR analysis

For gene expression analysis, rosette leaves of 3-week-old plants were collected. RNA was extracted using a GeneJET RNA Purification Kit (Thermo Scientific), digested with TURBO™ DNase (Ambion) and 1.5 µg were reverse-transcribed using a Transcriptor First Strand cDNA Synthesis Kit (Roche). The obtained cDNA was quantified by qPCR using LightCycler 480 SYBR Green I Master mix (Roche). The level of each transcript was normalized to that of *PROTEIN PHOSPHATASE 2A SUBUNIT A3* (*PP2AA3; At1g13320*). For each experimental point, leaves from at least five independent plants were pooled to form a single biological replicate, with three such independent biological replicates collected for each experimental condition. Primers used are listed in Suppl. Table 3.

### Polyprenol extraction and analysis

For polyprenol content analysis, rosette leaves of 3-week-old plants were used. The procedure of polyprenol extraction and analysis was described previously (Akhtar et al, 2017). Briefly, 1.5 g of tissue was freeze-dried, homogenized in a mixture of hexane : acetone [1:1, v/v] using an Ultra-Turrax T25 (IKA Labortechnik), 10 µg of internal standard (Prenol-14; Collection of Polyprenols, Institute of Biochemistry and Biophysics, Polish Academy of Sciences) was added and lipids were extracted for 72 h at room temperature in the darkness. The extracts were filtered and the remaining tissue was re-extracted three times. The extracts were combined, evaporated under a stream of nitrogen, and crude lipids were subjected to alkaline hydrolysis in a mixture of KOH : water : ethanol : toluene 1.14 : 1.14 : 6.2 : 7.5 (w/v/v/v) for 1 h at 95°C. Non-saponifiable lipids were extracted three times with hexane, loaded onto a silica gel 60 column, and purified using isocratic elution with 20% diethyl ether in hexane. Polyprenols were analyzed by HPLC/UV as described previously (Gawarecka et al, 2022) using a ZORBAX XDB-C18 (4.6 × 75 mm, 3.5 μm) reverse-phase column (Agilent, USA). Polyprenols were identified relative to authentic standards (Collection of Polyprenols, Institute of Biochemistry and Biophysics, Polish Academy of Sciences). The abundance of polyprenols was examined in For each experimental point, leaves from at least three plants were pooled, and three independent biological replicates (plants grown in three separate batches) were performed.

### Thylakoid isolation

Thylakoid membranes were isolated according to Krysiak et al, 2024. In short, rosette leaves of 3-week-old Arabidopsis plants were homogenized in a Waring blender in 20 mM Tricine-NaOH buffer (pH 7.5) supplemented with 330 mM sorbitol, 40 mM ascorbic acid, 15 mM NaCl, 4 mM MgCl₂, and 10 mM NaF. The homogenate was passed through Miracloth, and the filtrate was centrifuged at 2000 *g* for 4 min. After the supernatant was removed, the chloroplast pellet was osmotically shocked by resuspending it in 20 mM Tricine-NaOH buffer (pH 7.5) with 15 mM NaCl, 4 mM MgCl₂, and 10 mM NaF. It was then centrifuged at 6000 *g* for 10 min. The thylakoid pellet obtained was resuspended in 20 mM Hepes-NaOH buffer (pH 7.0) containing 330 mM sorbitol, 15 mM NaCl, 4 mM MgCl₂, and 10 mM NaF, and pelleted again at 6000 *g* for 10 min. The final thylakoid pellet was resuspended in a small volume of the same buffer using a Potter-Elvehjem homogenizer. Chlorophyll (Chl) concentration was measured spectrophotometrically in 80% (v/v) acetone extracts.

Each biological replicate was made by pooling leaves from at least five independent plants. Three independent biological replicates (i.e. plants grown in three separate batches) were collected for each experimental condition.

### Extraction of lipids from thylakoids

Total lipids were extracted from isolated *A. thaliana* thylakoid membranes (an amount of sample yielding 100 µg of chlorophyll *a*) by addition of chloroform : methanol (2:1, v/v) to obtain a final concentration ratio of chloroform : methanol : homogenate 8:4:3 (v/v) according to Folch et al, 1957. After phase separation, the organic phase was collected and washed with 5 M NaCl. The lipid-containing organic extracts were dried under a gentle stream of nitrogen, the obtained oily residue was dissolved in chloroform : methanol (2:1, v/v) and stored at -20 °C until lipid determination by high performance thin layer chromatography (HPTLC) was performed.

### Profiling of lipids from thylakoid membranes: TLC analysis of lipid classes

Lipid separation was performed as described before (Schaller et al, 2010). To achieve lipid separation concentrated lipid extracts with a defined chlorophyll *a* concentration (in a range of 5-10 µg) were applied to HPTLC silica gel 60 plates (Merck, Germany) with the CAMAG Linomat 5 in the form of bands and developed in TLC chambers based on a method described in Ventrella et al, 2007 with chloroform : methanol : acetic acid : water (75 : 13 : 9 : 3, v/v) as eluent. After the HPTLC separation, the lipids were stained with primuline (0.05% in acetone : water (80:20, v/v)) according to White et al, 1998. A TLC Visualizer CAMAG (Muttenz, Switzerland)) in UV 366 nm mode was used to visualize the HPTLC plates and the spots were analyzed using the software package WinCat provided by CAMAG (Muttenz, Switzerland). The content of the particular species of lipids was calculated relative to lipid standards, 2.5 μg each (Lipid Products, South Nutfield, UK), run on the same plate. The results were expressed relative to the amount of chlorophyll *a*.

Analysis was performed in three biological replicates (i.e. for plants grown in three separate batches), samples were collected in the same manner as described above for the thylakoid isolation procedure.

### Profiling of lipids from thylakoid membranes: LC–MS analysis of lipid species

Lipid extraction was performed as above, thylakoid sample (yielding to 200 μg chlorophyll) was supplemented with the internal standards 18:1 MGDG(d18) and 18:1 DGDG(d18) (Avanti Research). The finally obtained oily residue was dissolved in chloroform : isopropanol : methanol (1 : 2 : 4, v/v/v) containing 7.5 mM ammonium acetate. For details of the lipidomic analysis refer to the Supplementary materials. Lipid annotation was performed in MS-DIAL using the built-in lipidomics annotation workflow with a broad panel of lipid classes and adduct ions. Following MS-DIAL processing, the data were normalized using a LOESS-based approach combined with internal standards normalization used to correct for analytical variation and improve comparability between samples. The resulting data matrix was subsequently subjected to statistical analysis in Perseus (Max Planck Institute). Thylakoids were obtained from plants (n=5) grown in two independent batches.

### Membrane fluidity measurements

Membrane fluidity measurements were performed as described in Bykowski et al, 2021. Briefly, crude thylakoid membrane fractions were diluted to a Chl concentration of 2.5 µg/mL in a 20 mM Hepes-NaOH buffer (pH 7.5) containing 330 mM sorbitol, incubated for 10 min at 25°C, supplemented with 1 µM laurdan (6-dodecanoyl-N,N-dimethyl-2-naphthylamine) and incubated for a subsequent 30 min at 25°C. Steady-state fluorescence emission spectra were recorded at 25°C, followed by heating the sample to 38°C for 5 min and repeating the spectrum measurement. Spectra were recorded in the range of 400–600 nm after excitation at 390 nm using a Shimadzu RF-5301PC fluorimeter. Excitation and emission slits were set to 10 and 5 nm, respectively. Generalized polarization values were calculated according to the formula GP=(I_452_-I_502_)/(I_452_+I_502_), where I_452_ and I_502_ are fluorescence values recorded at wavelength 452 nm or 502 nm, respectively. Analysis was performed in three biological replicates (i.e. for plants grown in three independent batches), samples were collected in the same manner as described above for the thylakoid isolation procedure.

### Transmission Electron Microscopy (TEM) of chloroplasts

Samples for TEM analysis were prepared as described previously (Kowalewska et al, 2016). Material was cut from the middle part of the fifth leaf of the Arabidopsis rosette of 3 week-old plants. Specimens were analyzed with the help of the JEM 1400 electron microscope (Jeol) equipped with a 11 Megapixel TEM Camera MORADA G2 (EMSIS). Ultrastructural grana features such as grana diameter, height, number of layers in particular grana stack and plastoglobule diameter were calculated with the help of the ImageJ software (Abramoff et al, 2004). Measurements were conducted for 100 grana per each analyzed variant, originating from two biological replicates, i.e. two batches of independently grown plants. Significance was calculated using the one-way ANOVA with post-hoc Tukey test (p ≤ 0.05).

### Chlorophyll *a* fluorescence imaging

Chlorophyll *a* fluorescence images were recorded using the Maxi version of Imaging-PAM (Pulse-Amplitude-Modulation) chlorophyll fluorescence system (Heinz Walz, Germany). Measurements were performed at the indicated time-points over seven consecutive days for plants grown at control (22°C) and HS (38°C) conditions. The fully developed 3-week-old Arabidopsis plants were dark-adapted. Measurements were performed on same rosettes in each time point, i.e., plants were returned to the phytotron after each measurement session. For each genotype analysis was performed for three independently grown plants. The fluorescence images were recorded as described earlier (Mazur et al, 2021). Minimal (F_0_) fluorescence was determined using blue modulating light of 0.5 μmol photons m^−2^ s^−1^, and maximal fluorescence (F_M_) was measured for 0.84 s in saturation blue light pulse (2,700 μmol photons m^−2^ s^−1^). Next, the blue actinic light of 240 μmol photons m^−2^ s^−1^ was on, and saturation pulses at 20 s time intervals during 400 s were applied and F_M_^’^ values were measured. The recorded data were analyzed using ImagingWinGigE software and F_V_/F_M_ and Y(II) photosynthetic parameters were calculated. For each leaf, the data were normalized to 1 on day 0 of the control and HS conditions, respectively. For the presentation of the distribution of F_V_/F_M_ parameter within the rosettes, we used clipping masks of NIR-recorded images to filter signals originating from soil microorganisms. Additionally, for simultaneous assessment of PSI and PSII efficiency in steady state conditions we used Dual-PAM 100 device (Heinz Walz, Germany) as described in Bykowski et al, 2021 using actinic light of the intensity of 50 μmol photons m^−2^ s^−1^.

### Low-temperature chlorophyll fluorescence measurements of isolated crude thylakoid membrane fraction

For low-temperature fluorescence (77 K), measurements were performed on isolated crude thylakoid membrane fractions diluted to a chlorophyll (Chl) concentration of 10 µg/mL in a 20 mM Hepes-NaOH buffer (pH 7.5) containing 330 mM sorbitol, 15 mM NaCl, and 4 mM MgCl_2_. The crude thylakoid fraction was isolated following the protocol described in Mazur et al, 2016. For each genotype analysis was performed in three biological replicates (i.e. for plants grown in three separate batches), samples were collected in the same manner as described above for the thylakoid isolation procedure. 77 K fluorescence spectra were recorded using a Shimadzu RF-5301PC spectrofluorimeter in which excitation and emission beams were supplied by optical fibers. Samples containing thylakoids were placed in polytetrafluoroethylene cuvettes and immediately submerged in liquid nitrogen. Excitation wavelength was set at 440 nm and spectra were recorded in the range of 600 to 800 nm.

### Preparation of thylakoid-mimicking lipid multibilayers

MGDG and DGDG lipids were purchased from Larodan. *n*-Dodecyl-β-D-maltoside (DM), Tricine and KCl were obtained from Sigma-Aldrich. Mixture of polyprenols (Pren-9, -10 and -11) was provided by the Collection of Polyprenols, Institute of Biochemistry and Biophysics, Polish Academy of Sciences. Light harvesting complexes LHCII were isolated from fresh spinach (*Spinacia oleracea L*.) leaves as described previously (Krupa et al, 1987). LHCII-multibilayers were prepared as previously (Janik et al, 2013). Briefly, MGDG and DGDG were dissolved in chloroform at a molar ratio of 2:1. The LHCII complexes were suspended in 20 mM Tricine and 10 mM KCl buffer, pH 7.6, containing 0.03% DM. The mixture of MGDG and DGDG was transferred to glass test tubes and placed in a vacuum (<10^−5^ bar) for 30 min. Polyprenol was dissolved in hexane (5 mg in 0.5 ml) and, when indicated, added at the beginning of evaporation to the MGDG and DGDG mixture at a molar fraction of 0.25, 0.5, 1.0, and 2.5%. LHCII complexes were transferred to lipid films and incorporated into lipid membranes through mild sonication in an ultrasonic bath for 30 min. The molar ratio of LHCII complexes to lipids was 1:100, 1:200 (used for all samples containing polyprenols), and 1:300. To remove DM, the samples were incubated with Bio-beads adsorbent at 4°C for 12 h. Multilayers of LHCII and lipids were separated from the samples by centrifugation at 15,000 *g* for 5 min. The pellets were resuspended in 20 mM Tricine and 10 mM KCl buffer and used for measurements. Data were collected for three independent replicates of each experimental variant.

### Fluorescence Lifetime Imaging Microscopy

Fluorescence Lifetime Imaging (FLIM) measurements were performed using a confocal MicroTime 200 system (PicoQuant GmbH, Germany) coupled to an inverted microscope (Olympus IX71). The samples were excited using a pulsed laser with a wavelength of 470 nm and a repetition rate of 10 MHz. The laser beam was focused on the samples using a 60× water-immersion objective (NA = 1.2, Olympus UPlanSApo). Fluorescence photons were collected with a temporal resolution set to 16 ps. A 50 μm pinhole was used to select a single focal plane and reduce out-of-focus light. Scattered light was rejected using a ZT473RDCXT dichroic filter (Analysentechnik) and a 690/70 band-pass filter (Chroma Technology). The detection was accomplished with a silicon avalanche photodiode type SPCM-AQRH-TR Excelitas with timing resolution down to 250 ps. The acquired data were analyzed using SymPhoTime 64 software (PicoQuant GmbH, Germany).

### Fluorescence Lifetime Spectroscopy

Fluorescence intensity decay measurements were performed with a FluoTime 300 spectrometer (PicoQuant, Berlin, Germany) with a 470 nm laser head as an excitation source and a single-grating monochromator (1200 grooves/mm, blazed at 500 nm). The detection system comprised a microchannel plate photomultiplier tube (MCP-PMT PicoQuant) connected to a PicoHarp 300 time-correlated single photon counting (TCSPC) module (PicoQuant). The time-domain emission kinetics were recorded at 680 nm in front-face geometry under magic-angle (54.7°), with additional filters in the emission path: 635 nm notch filter and a 650 nm long-pass filter (both from Chroma Technology).

### Low-temperature fluorescence spectra of multibilayers

Low-temperature steady-state fluorescence measurements were carried out using the same instrument FluoTime 300 spectrometer (PicoQuant, Berlin, Germany). The sample was mounted in an Oxford Instruments OptistatDN cryostat, and the temperature (80 K) was controlled with an accuracy of ±1 K. Excitation was provided by the 470 nm laser head, and the emission was recorded in the range of 600-800 nm with a step size of 1 nm and an integration time of 0.5 s.

### Luciferase transactivation assay

To obtain constructs for the luciferase assay, a 700-bp region upstream of the *CPT7* ATG codon (corresponding to the putative *CPT7* promoter) was amplified by PCR, cloned into the pENTR/D-TOPO (Invitrogen) vector and transferred into the *pGWB635* vector (Nakamura et al, 2010) using the LR Clonase II Kit (Invitrogen). Full length *HSFA1A* cDNA was PCR-amplified, cloned into the pENTR/D-TOPO (Invitrogen) vector and subcloned into the *pGWB602* or *pGWB602Ω* vectors (Nakamura et al, 2010) using LR Clonase II Kit (Invitrogen). The resulting *pCPT7:LUC* or *35S:HSFA1A* constructs were transformed into the *Agrobacterium tumefaciens* GV3101 strain. Transformed bacteria were centrifuged, suspended in AS medium (10 mM MES-KOH pH 5.6; 1 mM MgCl_2_), supplemented with acetosyringone (150 µM final concentration) and incubated for 2 h in the dark. Leaves of 1-month-old tobacco (*Nicotiana benthamiana*) plants were infiltrated with transformed Agrobacterium carrying either *pCPT7:LUC* alone or a combination of *pCPT7:LUC* and *35S:HSFA1A*, cultivated for 2-3 days and subjected to a luciferase activity measurement using the NightSHADE LB 985 *in vivo* Plant Imaging System (Berthold). Luciferase activity was examined in discs cut from at least three individual leaves taken from three different plants; separate plants were used for transformation with different vectors (Cazzonelli and Velten, 2006).

### Chromatin immunoprecipitation (ChIP)

For ChIP experiments, aerial parts of 3-week-old wild-type and *35S:HSFA1A-HA* plants were collected. For each experimental point, leaves from at least five independent plants were pooled to form one biological replicate, with three such independent biological replicates (plants grown in three separate batches) for each experimental condition. Chromatin isolation and ChIP procedure were performed as described by Gendrel et al, (2005). The plant material was frozen in liquid nitrogen, powdered and 2 g were cross-linked. After stopping the cross-linking reaction with glycine (0.125 M final concentration), chromatin was isolated and prepared for ChIP. Anti-HA (Thermo Scientific, 26183) antibodies were coupled to Dynabeads Protein G (Invitrogen) and incubated overnight at 4°C with 10-fold diluted chromatin. After washing, elution, de-crosslinking and digesting with Proteinase K, the obtained DNA was precipitated with isopropanol (1 vol.) and sodium acetate (0.1 vol.), resuspended in water (100 µl) and purified using a QIAquick PCR Purification Kit (QIAGEN). ChIP enrichment of particular gene sequences was determined by qPCR using LightCycler 480 SYBR Green I Master mix (Roche).

### Statistical analysis

Statistical significance of the obtained experimental values was determined either by Student’s t test or one-way ANOVA with post-hoc Tukey test, as indicated.

## Results

### Expression of *CPT7* and polyprenol biosynthesis is upregulated in heat stress

Although the molecular function of CPT7 in Arabidopsis has been characterized (Akhtar et al, 2017), the molecular factors regulating the expression of *CPT7* and the synthesis of polyprenols remain unknown. While examining our transcriptomic data (Buszewicz et al, 2016) and publicly available microarray databases (Arabidopsis eFP Browser at http://bar.utoronto.ca; Winter et al, 2007), we found that heat stress upregulates the expression of *CPT7* (Suppl. Fig. S1). Moreover, *CPT7* was the only *cis*-prenyltransferase in Arabidopsis leaves whose expression was substantially affected during heat treatment (Suppl. Fig. S1), suggesting that *CPT7* might be specifically involved in the response to heat stress.

To investigate in detail the induction of *CPT7* transcript upon heat stress and its impact on CPT7-derived polyprenol content, we applied 24 h exposure to high temperature (38°C) and measured *CPT7* mRNA and polyprenol content in mature plants at multiple time points across the experiment. The duration of plant exposure to heat (24 h) was chosen based on the experimental schedules previously used in studies of Arabidopsis acclimation to heat (Chen et al, 2006). *CPT7* transcript level reached a peak of expression at 1 h of heat treatment, followed by a rapid decrease to levels similar to those observed in non-stressed plants (Fig. 1A). However, quantification of CPT7-derived polyprenols showed that the increase of their content starts at approx. 3 h when *CPT7* mRNA level is already declining and continues as the heat treatment persists (Fig. 1B), demonstrating that exposure to high temperature causes accumulation of polyprenols. Polyprenol levels remained elevated during recovery after heat stress, although they showed a small decrease over time, most likely due to dilution in growing tissues, in contrast to the trend described in non-stressed plants which accumulate polyprenols as they age (Fig. 1C) (Surmacz and Swiezewska, 2011). To check whether any of the remaining CPTs can substitute CPT7 in heat-induced production of the analyzed polyprenols, we examined their content in a heat-stressed *cpt7* null mutant (characterized in Akhtar et al, 2017). This analysis revealed that polyprenols-9, -10 and -11 are missing in both stressed and non-stressed *cpt7* plants (Suppl. Fig. S2), confirming the previous report (Akhtar et al, 2017) that CPT7 is the only enzyme responsible for the biosynthesis of these polyprenols and showing that other *cis*-prenyltransferases cannot compensate for its deficiency also in heat stress conditions.

**Figure 1.**
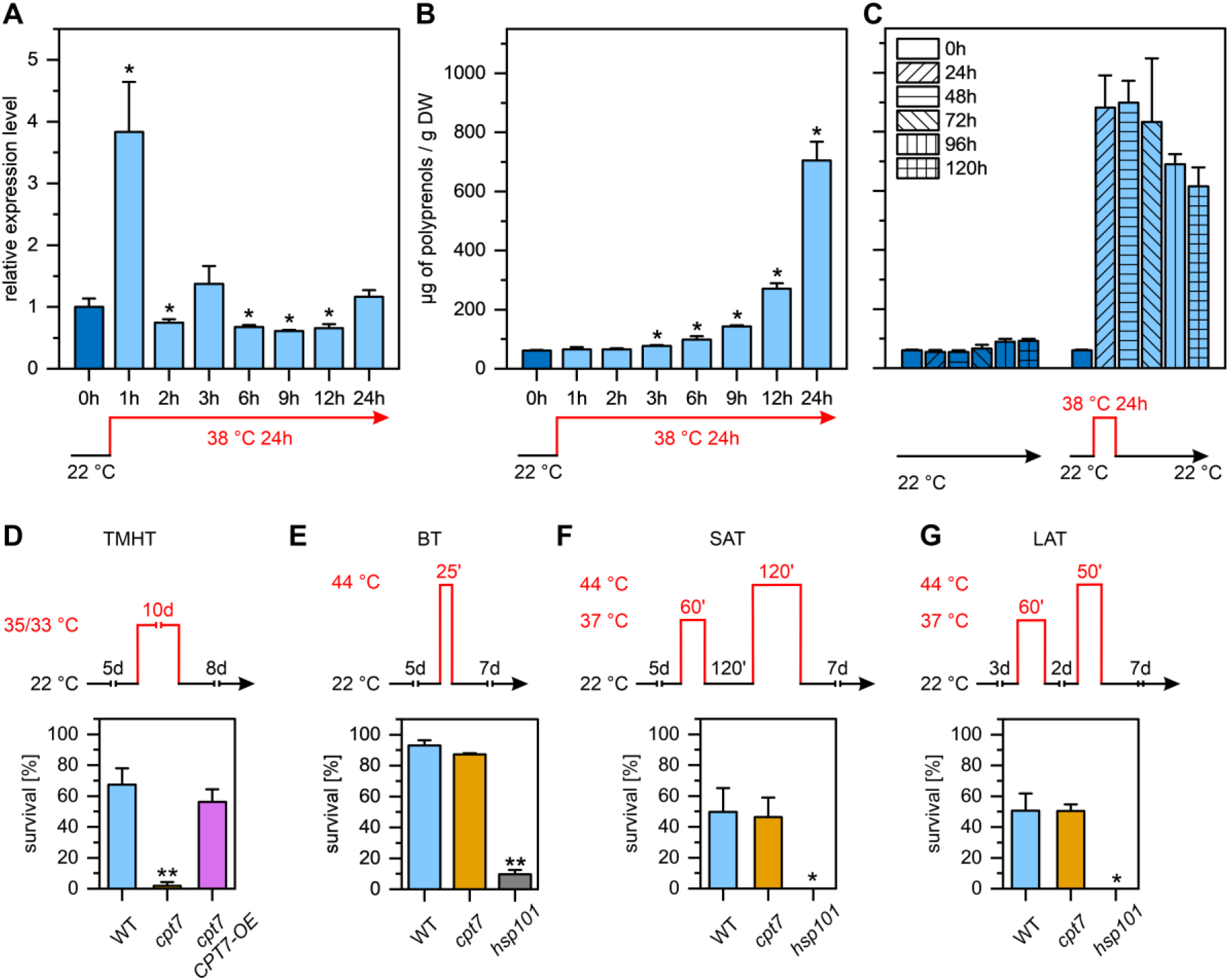
Heat stress-induced *CPT7* expression and polyprenol accumulation promote thermotolerance in Arabidopsis. A-C: Response of mature (3-week-old) Arabidopsis WT plants to heat stress (leaves were used for analysis). (A); RT-qPCR analysis of mRNA levels of *CPT7* during heat treatment. Expression levels are relative to *PP2AA3* and further normalized to 0 h. (B); Polyprenol content during heat treatment. (C); Polyprenol content in non-stressed plants or during heat treatment (38°C for 24 h) and subsequent recovery at 22°C. For panels A-C, means and SDs of three biological replicates (plants grown in three separate batches) are shown. Statistically significant differences (Student’s t-test) are indicated; * − *p*-value < 0.05. D-G: Results of different heat-stress assays applied to Arabidopsis seedlings (5d old). For TMHT (thermotolerance to moderately high temperatures - D), BT (basal thermotolerance - E), SAT and LAT (short- and long-term acquired thermotolerance, F and G, respectively) assays, stress and recovery conditions were applied as indicated by the schemes of heat stress regimes, and the plant survival rate was scored. Survival rate of Arabidopsis seedlings lacking chloroplast polyprenols is significantly decreased in the TMHT assay, in which WT, *cpt7*, and *cpt7 CPT7-OE* plants were used. For BT, SAT and LAT assays *hsp101* plants were used as a positive control since HSP101 is required for tolerance to severe heat stress but not for chronic heat stress at moderately high temperatures (Yeh et al, 2012). For D-G panels, data are presented as mean values and SD of four replicates (25 seeds were sown in the opposite position on each plate, two plates were analyzed for each experiment, resulting in four replicates). ** − *p*-value < 0.01; * − *p*-value < 0.05 (versus WT plants, Student’s t-test).

### *cpt7* null mutants are hypersensitive to prolonged heat treatment

To assess whether the lack of CPT7-derived polyprenols effects Arabidopsis physiology under heat stress, we tested *cpt7* seedlings for tolerance to moderately high temperatures (TMHT), since polyprenols accumulate slowly during prolonged exposure to elevated temperatures. To this end, 5-day-old WT, *cpt7*, and *cpt7 CPT7-OE* plants were exposed for 10 days to an elevated temperature of 35/33°C, followed by 8 days of recovery at non-stress conditions (22°C). While WT seedlings displayed approx. 70% survival rate, the *cpt7* plants barely survived (Fig. 1D). At the same time the survival rate of the *cpt7 CPT7-OE* lines was restored similarly as observed for WT and consistently, in the leaves of the *cpt7 CPT7-OE* plants, *CPT7* transcript level and polyprenol content reached almost half of the values noted for WT (Suppl. Fig. S3). Thus the amount of constitutively produced polyprenols (*CPT7* is expressed under 35S promoter) is sufficient for TMHT. This result clearly demonstrates that plastidial polyprenols are essential for adaptation to prolonged heat treatment as they promote plant survival under such conditions. However, such a positive effect of polyprenols was not registered for other tested heat stress protocols (Fig. 1E-G). We could not detect any changes in the basal and acquired thermotolerance of *cpt7* mutant compared to WT plants (Fig. 1E-G), suggesting that polyprenols are dispensable for short-term extreme heat stress.

In parallel, the response to moderately high-temperature stress in mature 3-week-old *cpt7* and control plants was tested. Although the F_V_/F_M_ values decreased over successive HS days in all analyzed plants (Fig. 2A,B,C) the most significant decline was observed for *cpt7* while the least for *CPT7-OE* plants (Fig. 2C,F). No statistically significant differences in F_V_/F_M_ or Y(II) values were observed between the studied lines under control conditions (22°C) and before HS application (Fig. 2H, Suppl. Fig. S4). Moreover, while the initial values of Y(II), parameter that determines the effective yield of PSII, were similar in all tested plant lines and underwent decrease from day 2 of HS (Fig. 2D,G), significantly lower average Y(II) values were observed in the *cpt7* plants compared to the other analyzed lines from the day 5 of HS (Fig. 2E,G).

**Figure 2.**
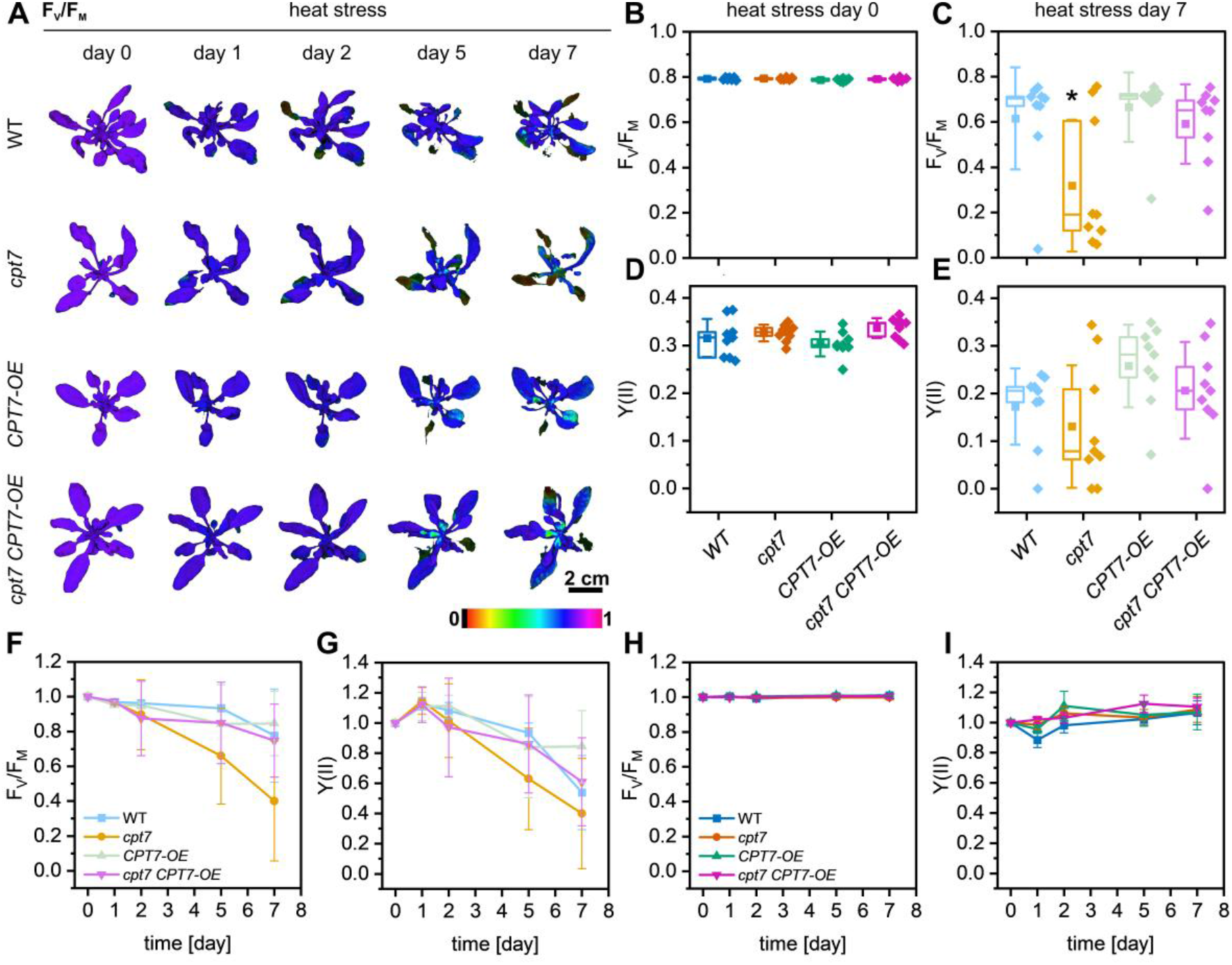
Mature *cpt7* plants are hypersensitive to prolonged heat treatment. Photosynthetic efficiency in 3 week-old plants lacking chloroplast polyprenols is decreased upon HS. WT, *cpt7*, *CPT7-OE*, and *cpt7 CPT7-OE* plants were grown in HS (38°C) for 7 days. PAM-imaging measurements of photosynthetic efficiency were performed for the same rosettes through the experiment for control plants and 1, 2, 5, and 7 days of HS (n = 9 per each variant; three leaves from three different plants). (A); visualization of F_V_/F_M_ values on exemplary rosettes during the HS exposure; (B-C); F_V_/F_M_ parameter and (D-E); Y(II) parameter values obtained at the beginning and end of HS experiment; (F-G); changes in F_V_/F_M_ (F) and Y(II) recorded on successive days of HS; (H-I) – F_V_/F_M_ and Y(II) profiles observed for age-matched plants grown at control conditions (22°C), please note that F_V_/F_M_ visualization and box plots for control plants are shown in Suppl. Fig. 4; the data on panels F-I were normalized to 1 on day 0 of the control (H,I) and HS (F,G) conditions, respectively; for box plots (B-E) the bottom and top of each box represent 25 and 75th percentiles, respectively, data points visible at the right side of each box represent values obtained for individual measurements, results marked with black asterisk differ significantly from WT (p < 0.05, Levene’s test for variance homogeneity, subsequently one-way ANOVA with Tukey post hoc test, n = 9). Whiskers denote SD. Large SD recorded for the *cpt7* mutant on the seventh day of HS (C, E) reflects the occurrence of necrotic processes in a substantial portion of the examined rosette leaves.

To ensure reliable biochemical and microscopic analyses and to avoid misinterpretation of data due to the formation of necrotic changes in the leaves that might occur after prolonged HS treatment (see Fig. 2 legend) 24 h of HS was employed in subsequent experiments. We also did not further analyze *cpt7 CPT7-OE* plants since their photosynthetic parameters did not significantly differ from those of WT.

Taken together, the results of the above *in vivo* experiments for the first time document the long-sought-after physiological role of polyprenols in plant response to environmental stress.

### CPT7-derived polyprenols are crucial constituents of thylakoid membranes that affect their properties

To characterize the cellular mechanisms underlying the role of polyprenols in plant response to heat stress, we analyzed selected biochemical features of previously described (Akhtar et al, 2017) *cpt7* and *CPT7-OE* plants. We have not detected any significant differences in the levels of chlorophyll *a*, chlorophyll *b*, carotenoids or selected chlorophyll-binding proteins between the studied genotypes (Suppl. Fig. S5).

Since the lipid profile of biological membranes undergoes adjustment in response to various environmental stimuli including heat, we have quantified the lipid content of thylakoids isolated from mature WT, *cpt7* and *CPT7-OE* plants grown under control or heat stress conditions (Fig. 3 and Suppl. Fig. S6). For all analyzed genotypes, four major thylakoid membrane lipid species, monogalactosyldiacylglycerols (MGDG), digalactosyldiacylglycerols (DGDG), sulfoquinovosyldiacylglycerols (SQDG) and phosphatidylglycerols (PG), were detected. Although profiles of analyzed lipids were qualitatively identical across analyzed genotypes, *cpt7* plants grown in control conditions displayed a lowered level of MGDG compared to WT, while overproduction of polyprenols in *CPT7-OE* plants did not cause any significant changes in the content of analyzed lipid classes. In our analysis, heat treatment caused a substantial increase in the content of MGDG and DGDG per equal chlorophyll amount across all studied genotypes and reduced the difference in MGDG content between WT and *cpt7* plants (Fig. 3A).

**Figure 3.**
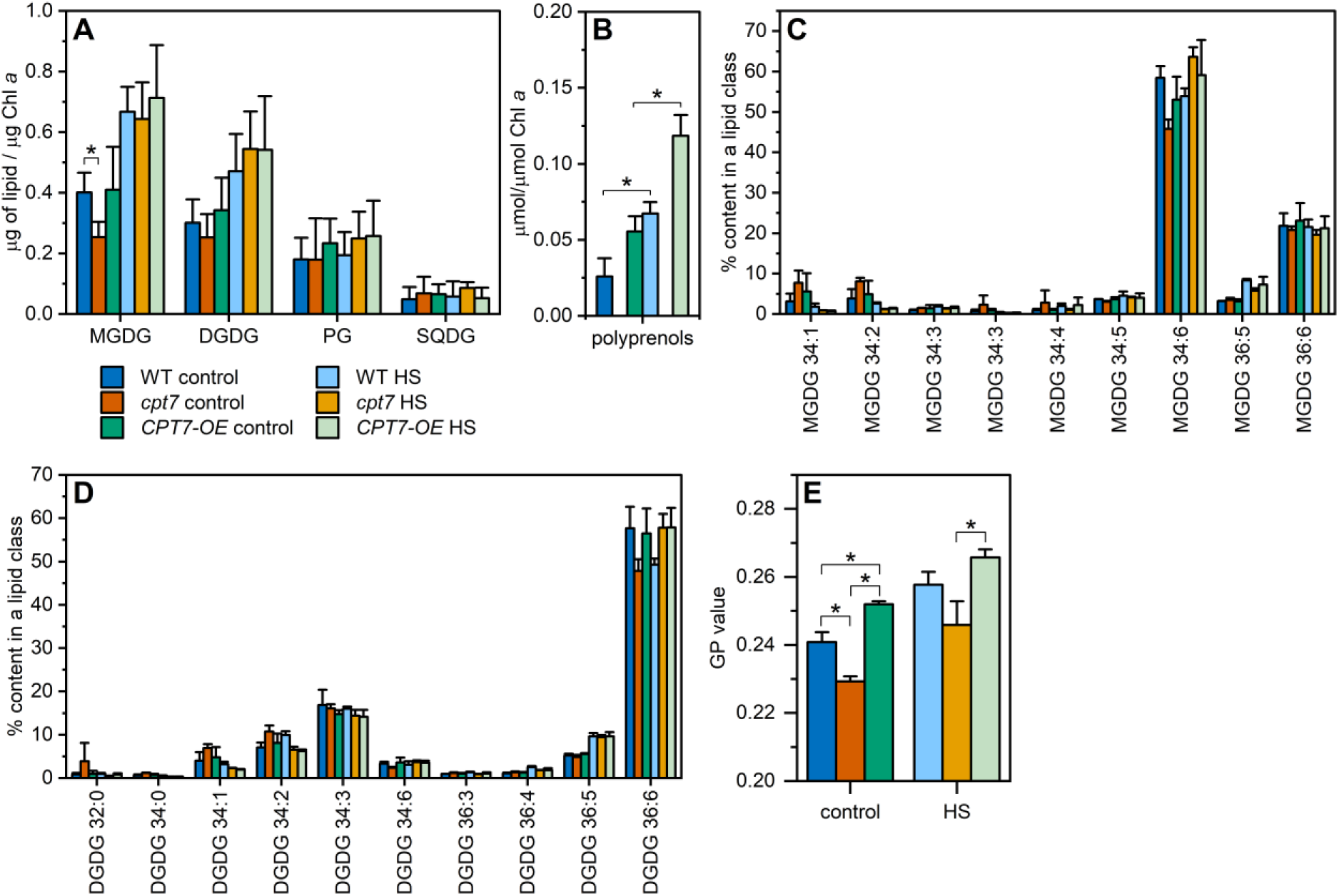
Lipid composition and fluidity of thylakoid membranes are affected by polyprenols. For the analyses of lipid profiles and membrane fluidity, thylakoids of 3 week-old WT, *cpt7*, and *CPT7-OE* plants grown in non-stressed or heat-stressed (38°C) conditions were isolated. (A) content of dominating acyl lipid constituents of thylakoid membranes: monogalactosyldiacylglycerols (MGDG), digalactosyl-diacylglycerols (DGDG), phosphatidylglycerols (PG), and sulfoquinovosyldiacylglycerols (SQDG) (24 h HS). (B) polyprenol (Pren 9-11) content (24 h HS). (C-D) relative content of MGDG (C) and DGDG (D) species (48 h HS). (E) thylakoid membrane fluidity (24 h HS), measured using laurdan as a reporter, and expressed as generalized polarization (GP), see Materials and Methods section. For all experiments, means and SDs from at least two biological replicates (plants grown in at least two independent batches, n = 5) are shown. Statistically significant results (Student’s t-test) are indicated; * − *p*-value < 0.05. Statistical analysis for panels C and D is provided in Table S1.

The HPLC-MS analysis of lipid species (Fig. 3C,D and Suppl. Table S1) revealed that, at the control temperature, the content of MGDG 34:6 and DGDG 36:6 was significantly reduced while the content of MGDG 34:1 and 34:2 as well as DGDG 32:0, 34:1 and 34:2 was increased in *cpt7* plants compared to WT. Heat stress increased MGDG 34:6 and DGDG 36:6 in *cpt7*, while in WT, the content of these MGDG and DGDG forms decreased. Moreover, heat stress affected all genotypes in a similar manner with regard to the MGDG 34:1 and 34:2 forms, causing their levels to decrease, and the MGDG 36:5 and DGDG 36:5 forms, whose levels increased. Differences in anionic lipid content were not statistically significant either among the genotypes studied or under the temperature conditions examined (Suppl. Fig. S6A,B).

As expected, heat stress caused an increase in the level of polyprenols (Pren 9-11) in thylakoids both in WT and *CPT7-OE* plants (Fig. 3B). Interestingly, the content of polyprenols in WT thylakoids was approximately 0.03 µmol/µmol Chl *a* in control conditions, showing that polyprenols should be considered noticeable constituents of thylakoid membranes. Moreover, the polyprenol content in *CPT7-OE* plants was doubled compared to WT (Fig. 3B). The analysis of total fatty acid profiles did not reveal significant differences between the tested genotypes neither at optimal temperature nor under HS conditions, which indicates that the lack of polyprenols, which are polyunsaturated lipids, is not compensated for at the level of fatty acid saturation (Suppl. Fig. S6).

Previous studies on Arabidopsis (Akhtar et al, 2017) and tomato (*Solanum lycopersicum*) plants (Van Gelder et al, 2018) have shown that polyprenols reduce the fluidity of thylakoid membranes. Since the plants used in both studies were grown under control conditions, we decided to check whether heat treatment further modulates the effect of polyprenols. To this end, we employed laurdan as a reporter to measure membrane fluidity of thylakoids isolated from WT, *cpt7* and *CPT7-OE* plants grown in either standard or heat stress conditions. In accordance with previous reports, a lack of polyprenols resulted in a more fluid state of thylakoid membranes (expressed by a lower GP value) obtained from plants grown in standard conditions (Fig. 3E). When analyzing thylakoids isolated from plants subjected to heat stress, an increase in membrane rigidness could be observed for all plant lines, which could be attributed to acclimation to high temperature. Polyprenol deficiency did not considerably affect this response in heat-stressed plants.

To gain further insight into the impact of polyprenol deprivation on plastids, a comparison of the glycosylated plastid protein profile was performed, which showed only minor quantitative changes between *cpt7* and *CPT7-OE* plants (Suppl. Fig. S7 – S9 and Suppl. Table S2).

While polyprenols clearly affect membrane fluidity, their main biological function might be related to other cellular events besides counteracting the liquefying effect of high temperature exerted on thylakoid membranes.

### Polyprenols affect the ultrastructure of the chloroplast thylakoid network and plastoglobule nanomorphology

Since heat stress is known to affect photosynthesis (Hu et al, 2020) and polyprenols are plastidial lipids accumulating in response to heat treatment, we performed in-depth studies to investigate how polyprenols affect structural and functional aspects of the chloroplast thylakoid network. We decided to check whether polyprenols affect the ultrastructure of chloroplasts and influence heat-induced changes in their organization. The ultrastructure of mesophyll chloroplasts of all examined genotypes in both control and heat stress conditions was typical for Arabidopsis plants (Suppl. Fig. S10). The thylakoid network of all examined plants was formed by stacked grana thylakoids and unstacked stroma thylakoids connected tightly to each other (Fig. 4A-F). To address detailed ultrastructural differences between the examined plants, measurements of grana structural parameters were performed (Fig. 4G-J). A significantly lower diameter was measured for heat-stressed *cpt7* plants when compared to WT (Fig. 4G). Moreover, the height of grana stacks was lower in *cpt7* plants when grown in control conditions (Fig. 4H).

**Figure 4.**
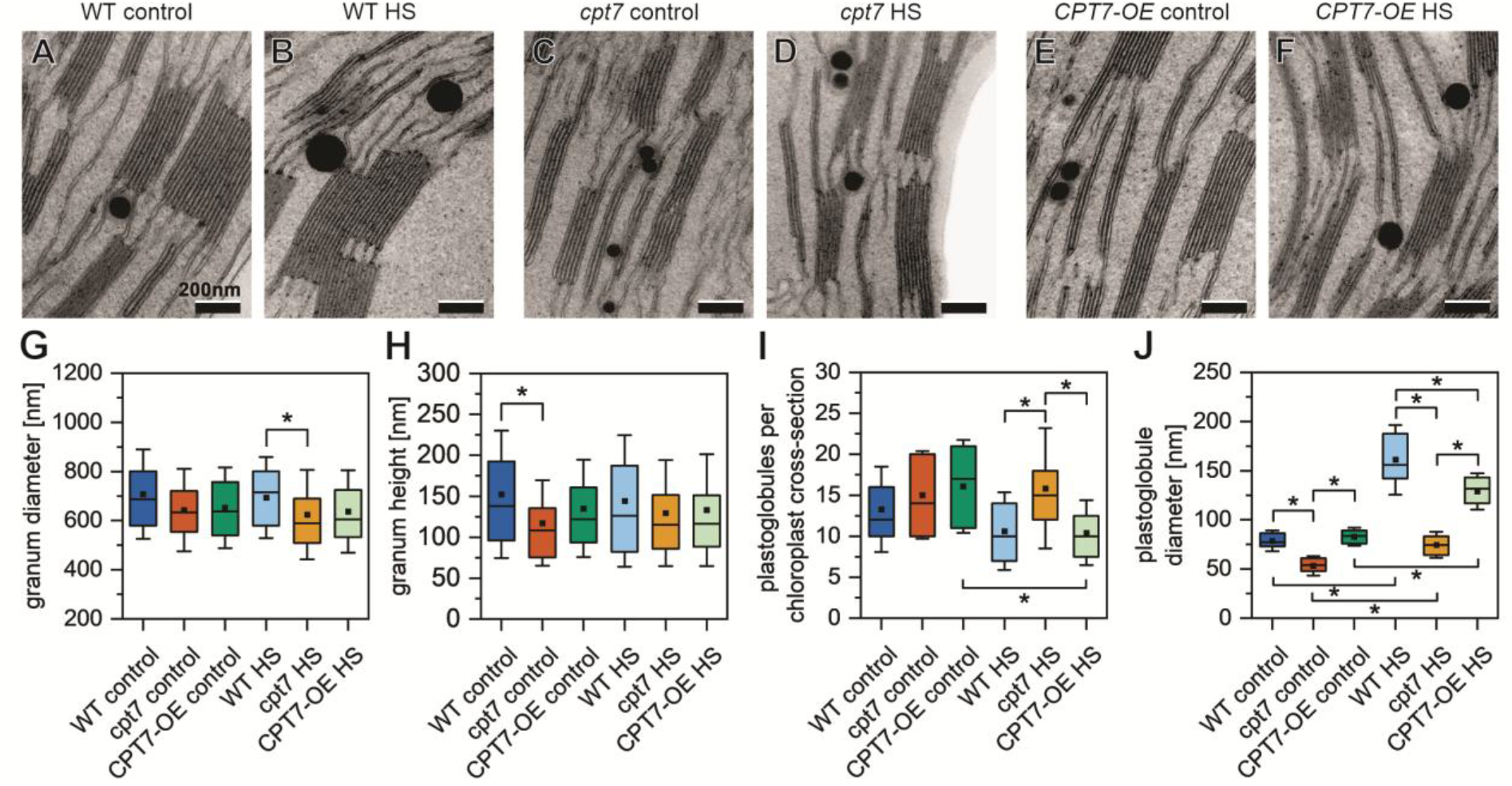
Polyprenols affect the structure of the thylakoid network of Arabidopsis plants. Mesophyll tissue of 3 week-old WT, *cpt7,* or *CPT7-OE* plants grown in standard or heat stress (24 h at 38°C) conditions was fixed for transmission electron microscopy analysis. A-F – electron micrographs of mesophyll chloroplasts of WT (A, B) *cpt7* (C, D) and *CPT7-OE* (E, F) plants in control (A, C, E) and HS conditions (B, D, F). G-J – grana structural parameters: diameter (G), height (H), number of plastoglobules per chloroplast cross-section (I), and plastoglobule diameter (J). The amount of polyprenol mainly influences plastoglobule morphology. Observations were performed for two independent biological replicates (independent plant batches). Numeric data are means and SDs from at least 25 independent measurements. Bar size for all images = 200 nm. Statistically significant differences (for G and I Levene’s test for variance homogeneity, subsequently one-way ANOVA with Tukey post hoc test, n = 100 panel G, n = 23-33 panel I; for H and J Levene’s test for variance homogeneity, subsequently Welch ANOVA with Games-Howell post hoc test, n = 100 panel H, n = 22 panel J) are indicated; * − *p*-value < 0.05.

Studies performed on tomato plants showed that polyprenol deficiency increases plastoglobule number per chloroplast (Van Gelder et al, 2018). While we have not found changes in plastoglobule count between the tested Arabidopsis lines when grown in control conditions, a significant decline in their number was noted in WT and *CPT7-OE* plants subjected to heat stress; such phenomenon was not observed in *cpt7* plants, where these values remained unchanged regardless of the growth temperature (Fig. 4I). Moreover, there was a significant decrease in the plastoglobule diameter in *cpt7* plants grown in control conditions (Fig. 4J). When heat stress was applied, an increase in plastoglobule diameter was observed across all lines, although it was significantly lower for *cpt7*.

These observations clearly indicate that polyprenols affect the architecture of thylakoids and plastoglobules.

### Polyprenols modulate arrangement of the photosynthetic complexes and plant NPQ performance

It is known that lipid compounds can influence arrangement of photosynthetic apparatus; however, this was not studied in the context of polyprenols. To study the organization of photosynthetic apparatus, we employed a low-temperature (77 K) chlorophyll fluorescence measurement technique that can assess changes in the organization of photosynthetic complexes. The emission spectra obtained for WT, *cpt7* and *CPT7-OE* plants, grown under control or heat-stress conditions (Fig. 5A), had a shape typical for Arabidopsis plants (Mazur et al, 2019). The difference spectra revealed altered contributions of photosystem I (PSI, peak at 734 nm) and photosystem II (PSII, peak at 682 nm) among all studied lines (Fig. 5B). Moreover, both the *cpt7* mutant and the *CPT7-OE* line displayed a positive peak at 700 nm, which might be related to increased aggregation of LHCII complexes or, alternatively, to emission from PSI antennae. In the VIS absorption spectra, however, we did not observe increased absorption at 535 nm among the studied lines (Suppl. Fig. S11) that would clearly confirm LHCII aggregation (Ilioaia et al, 2011). Moreover, a higher contribution of photosystem II signal and a lower contribution of photosystem I signal in plants subjected to heat stress were observed for all analyzed genotypes, with the highest increase of PSII contribution observed for *cpt7* (Fig. 5C).

**Figure 5.**
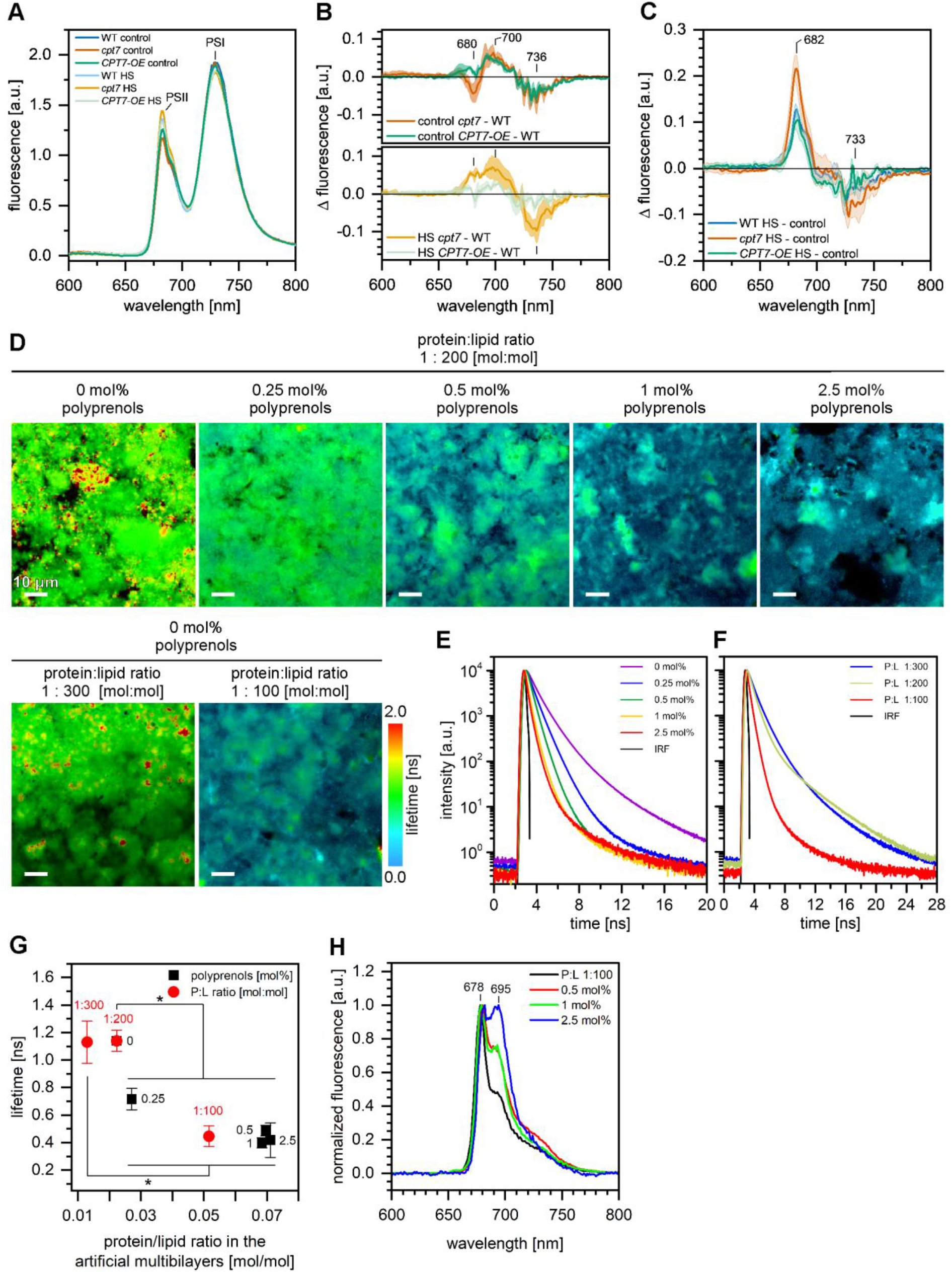
Polyprenols affect the molecular organization of photosynthetic complexes. A-C - Low temperature (77 K) fluorescence emission spectra (ex 440 nm) of control and HS treated plants (A); differential *cpt7*-minus-WT and *CPT7-OE*-minus-WT fluorescence emission spectra in control and HS conditions (B); differential HS-minus-control fluorescence emission spectra in WT, *cpt7* and *CPT7-OE* plants (C); fluorescence spectra were normalized to an equal area under the curves; the shade indicates SD (n = 2; thylakoid obtained from rosettes grown in two independent batches). Thylakoids of WT, *cpt7*, and *CPT7-OE* Arabidopsis plants grown in standard or heat stress (24 h at 38°C) conditions were analyzed. D - FLIM images of lipid multibilayers containing LHCII and galactolipids in 1:200 ratio without (0 mol%) or supplemented with 0.25, 0.5, 1.0, 2.5 mol% of polyprenols. Additionally, multibilayers depleted with polyprenols were prepared in protein:galactolipid ratios of 1:100 and 1:300; scale bar = 10 μm (representative images are shown). E, F - Time-resolved fluorescence decay profiles corresponding to the FLIM images of LHCII–galactolipid multibilayers shown in D, that were fitted by iterative reconvolution with the instrument response function (IRF). G - Amplitude-averaged fluorescence lifetimes, calculated over entire FLIM images. Asterisks indicate significant differences (p < 0.05, Levene’s test for variance homogeneity, subsequently Welch ANOVA with Games-Howell post hoc test, n = 6-9 per variant). H - Low-temperature (80 K) fluorescence emission spectra (ex 470 nm) of multibilayers; spectra are normalized to the maximal value; representative spectrum for each variant is shown. Multibilayers prepared in three independent replicates were analyzed for D-H. In Figure 5D and G, protein/galactolipid ratio is referred to as the protein/lipid ratio.

To better understand how polyprenols may influence the organization of photosynthetic proteins, including LHCII aggregation, in the membrane, we used a simplified setup of thylakoid-mimicking multibilayers. Multibilayers were prepared from spinach LHCII, commercially available thylakoid membrane galactolipids, and chloroplast-characteristic polyprenols (Pren-9–11) purified from plants. The purity of three independent LHCII preparations was assessed by SDS-PAGE, and the purest one, free of detectable contaminating proteins, was used for all experiments (Suppl. Fig. S12A-B). This allowed us to prepare multibilayers with controlled amounts of all components. Importantly, the entry concentrations of the components did not directly reflect their final concentrations in the multibilayers. We therefore determined the final protein/galactolipid ratio by quantifying MGDG, DGDG and PG on HP-TLC plates per equal amount of Chl, which is proportional to the LHCII content (Suppl. Fig. S12C-D). We determined the final polyprenol concentrations in the multibilayers by HPLC-MS (Suppl. Fig. S12E). Finally, CLSM of multibilayers stained with the lipid dye DiOC_18_(3) showed co-localization of LHCII autofluorescence (a signal with maximum at 680 nm, emitted by chlorophylls bound within the LHCII complex) with the lipid membranes (Janik et al., 2013) in all preparations, regardless of protein/galactolipid ratio or polyprenol content, confirming LHCII incorporation into the multibilayers (Suppl. Fig. S13A-C).

In polyprenol-free samples, increasing the amount of LHCII in the mixture resulted in a higher protein/galactolipid ratio in the final multibilayers (Suppl. Fig. S12D). Adding polyprenols (0.25–2.5 mol%) significantly increased LHCII incorporation into the multibilayers (Suppl. Fig. S12D). Polyprenols at 0.5, 1.0, and 2.5 mol% (entry concentrations) had a similar effect. In each case, the increase exceeded the one obtained by doubling the amount of LHCII in the polyprenol-free mixture (Suppl. Fig. S12D). Thus, polyprenols at entry concentrations of 0.5 mol% or higher raise LHCII incorporation to levels that cannot be reached by doubling the entry amount of the protein alone.

Next, using the final protein/galactolipid ratios, we examined how LHCII incorporation affects its fluorescence lifetime and aggregation state. FLIM showed that protein/galactolipid, P:L, ratios above 0.05 (mol/mol) in multibilayer caused a significant shortening of the average Chl *a* fluorescence lifetime, to approximately 0.4–0.5 ns. Similarly short lifetimes were observed in samples with added 0.5, 1.0, and 2.5 mol% polyprenols, whose final protein/galactolipid ratios were higher than in the polyprenol-free P:L 1:100 sample (Fig. 5D-G). Such short lifetimes indicate fluorescence quenching, consistent with increased LHCII aggregation. To verify the FLIM data, particularly the short lifetime components, we used time-correlated single-photon counting (TCSPC) with higher temporal resolution (Suppl. Fig. S14A-C). The results agreed with the FLIM data (Fig. 5G). They confirmed a similar degree of quenching in all samples with increased protein/galactolipid ratios, regardless of whether the ratio was raised by doubling the amount of LHCII or by adding ≥ 0.5 mol% polyprenols.

To characterize the aggregates more directly, we recorded low-temperature (80 K) Chl *a* fluorescence emission spectra of all samples (Suppl. Fig. S14D). Here we focus on the multibilayers with increased final protein/galactolipid ratios. Their fluorescence lifetimes did not differ significantly, but the samples showed different levels of aggregation, as reflected by ∼700 nm emission band (Fig. 5H). Compared with the polyprenol-free sample (P:L 1:100), adding 0.5 and 1.0 mol% polyprenols increased the aggregation-related emission. At 2.5 mol%, the effect was even stronger, even though the final protein/galactolipid ratio was not higher than in the 0.5 and 1.0 mol% samples (Fig. 5H, Suppl. Fig. S12D). Together, these results show that polyprenols both markedly increase LHCII incorporation into multibilayers and influence LHCII aggregation. Low-temperature fluorescence detected an additional effect of polyprenols on LHCII aggregation, beyond what the higher protein/galactolipid ratio alone would explain. The lifetime measurements did not detect this effect, which suggests that polyprenols promote the formation of specific aggregated states of LHCII. It should be noted, however, that the effects of polyprenols observed in biomimetic membranes cannot be directly extrapolated to native thylakoid membranes, which are far more complex and whose composition cannot be fully controlled. In particular, a change in the level of one component, whether caused by mutation or by growth conditions, frequently alters the levels of others. Such secondary changes may result from both signaling-mediated regulation and biophysical interactions, which are difficult to separate. Therefore, the physiological relevance of polyprenol-induced LHCII aggregation requires further study. Nevertheless, our *in vitro* system demonstrates that polyprenols can substantially influence protein behaviour in the membrane and points to a direction for future research.

Finally, we investigated if polyprenols affect photosynthetic performance in response to elevated temperature (24 h at 38°C). No substantial differences in F_V_/F_M_ values, photosynthetic performance of photosystem I (Y(I)) and photosystem II (Y(II) as well as steady-state level of photochemical and (qL) non-photochemical (NPQ) quenching parameters were observed across the tested genotypes with the exception of significant increase in qL in 24h-heat-stressed *cpt7* mutant (Suppl. Fig. S15). Further light induction curve analysis of NPQ was performed using PAM imaging, enabling easier analysis of the same plant regions in subsequent days of stress conditions application. The NPQ induction curve shape across all three analyzed genotypes was similar under non-stressed conditions (Fig. 6). After 24 h at 38°C, slight differences were observed; however, no significant effect of temperature on the NPQ relaxation pattern or on these parameter values was observed across all analyzed plants. Two days of heat treatment, however, significantly affected NPQ in *cpt7* plants, particularly in the shape of the induction curve, with no quick relaxation phase present. The distinction between *cpt7* and WT, as well as *CPT7-OE*, was even more sharply visible after 5 days of HS, where the NPQ induction curve shape in *cpt7* was similar to one registered for 2 days of HS, but further NPQ values decrease was evident. Interestingly, in WT and *CPT7-OE*, although NPQ values were moderately lower than in control conditions, the curve shape clearly indicated that a short time-relaxation phase was still present (Fig. 6).

**Figure 6.**
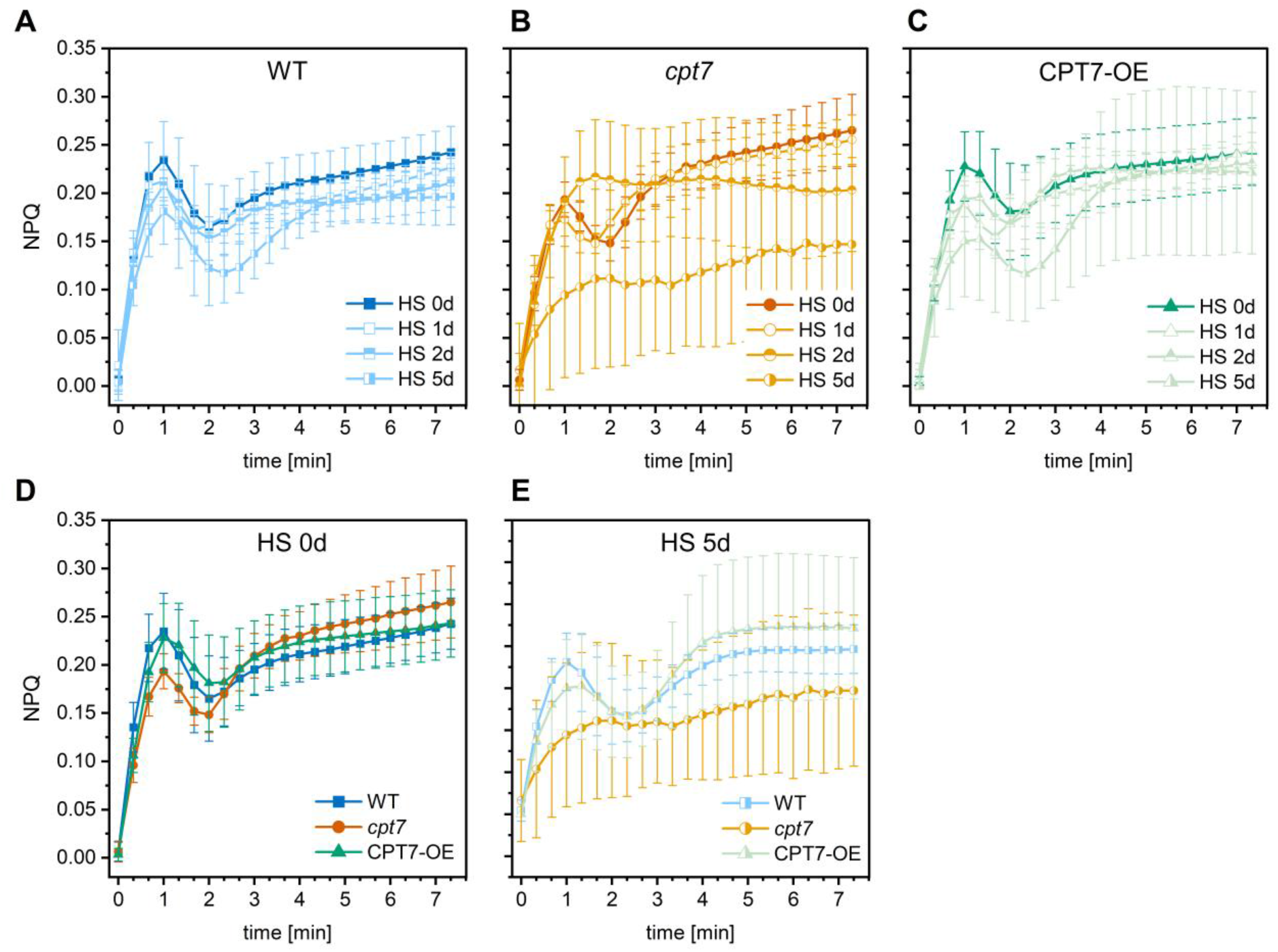
Polyprenols affect the induction of non-photochemical quenching (NPQ) in plants exposed to prolonged heat stress (HS). A-C - NPQ induction curves of dark-adapted 3 week-old plants illuminated for 440 s with actinic light (240 μmol photons s^-1^ m^-2^). (A); WT, (B); *cpt7*, (C); *CPT7-OE* plants from control (HS 0d) and HS conditions applied for 1 (HS 1d), 2 (HS 2d), and 5 (HS 5d) days. D and E panels present induction curves for control (D) and 5-day heat-stress (E) plants for all analyzed genotypes for direct comparison. Data are mean values (n = 9 per each variant; three leaves from three different plants), and whiskers denote SD.

These observations support the concept that polyprenols modulate chloroplast responses to external stimuli, particularly for longer heat stress exposure.

### HSFA1 transcription factors directly regulate the expression of *CPT7* and accumulation of polyprenols in heat stress

Heat shock transcription factors (HSFs) are master regulators of the plant heat stress response, acting as activators or repressors of genes involved in acclimation to high temperature (Scharf et al, 2012). As *CPT7* is upregulated shortly after heat stress is applied, we decided to check whether transcription factors of the HSFA1 group, acting at early stages of the heat response (Liu et al, 2011; Yoshida et al, 2011), are responsible for the activation of *CPT7* expression. As all four HSFA1s are highly redundant, we used quadruple (*QK*) *hsfa1* mutants (Liu et al, 2011) and measured *CPT7* mRNA level before and during heat treatment. RT-qPCR analysis showed that, in contrast to WT lines, heat treatment resulted in only minor upregulation of the level of *CPT7* transcript in *QK* plants (Fig. 7A). This indicated that HSFA1s are required for full induction of *CPT7* expression. To check if individual HSFA1s are sufficient for the induction of *CPT7*, we measured the level of *CPT7* mRNA in triple (*TK*) *hsfa1* mutant lines (Liu et al, 2011) before and after 1 h of heat treatment. It was noted that heat-treated *bTK* (*hsfa1a,d,e*), *dTK* (*hsfa1a,b,e*) and *eTK* (*hsfa1a,b,d*) lines displayed downregulation of the *CPT7* transcript (Fig. 7B), resulting in an intermediate level of transcript when compared to WT and *QK* lines, showing that HSFA1B, HSFA1D and HSFA1E are individually able to partially induce *CPT7* transcription. On the other hand, HSFA1A alone was sufficient to activate the expression of *CPT7* since the *CPT7* mRNA was not downregulated in *aTK* (*hsfa1b,d,e*) plants (Fig. 7B). Interestingly, the *CPT7* transcript level was also decreased in non-stressed *QK* plants when compared to the WT line (Fig. 7B), indicating that HSFA1s regulate its expression not only upon heat stress but also in standard growth conditions.

**Figure 7.**
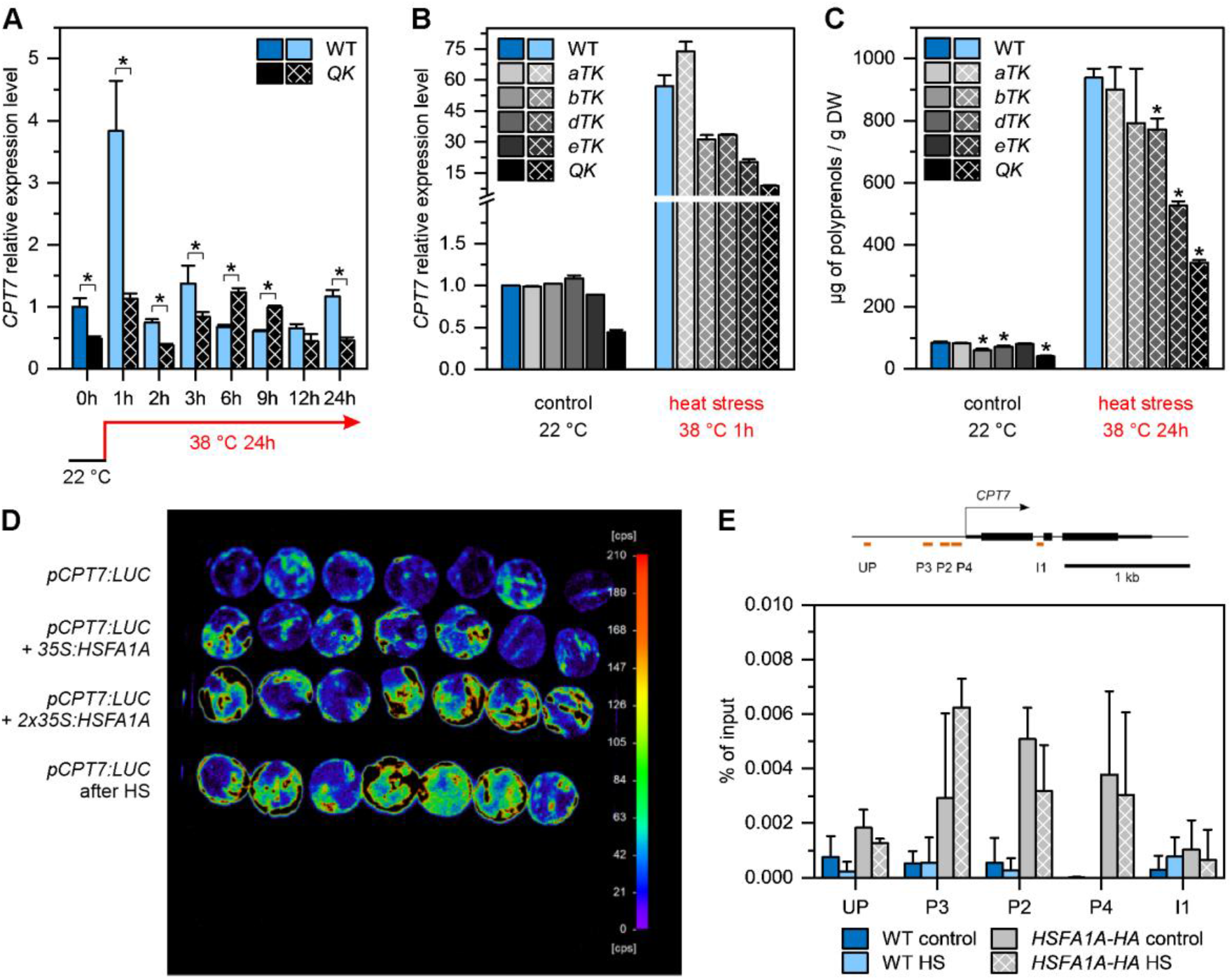
HSFA1 transcription factors regulate the expression of *CPT7* and polyprenol accumulation in both control and heat stress conditions. (A) RT-qPCR analysis of mRNA levels of *CPT7* in 3 week-old wild type (WT) and *hsfa-1* quadruple mutant (*QK*) plants during heat treatment. Expression levels are relative to *PP2AA3* and further normalized to 0 h in WT. (B); RT-qPCR analysis of mRNA levels of *CPT7* in WT and *hsfa1* triple (*TK*) and *QK* mutant plants before and after 1 h of heat treatment. Expression levels are relative to *PP2AA3* and further normalized to 0 h in WT. (C) Quantitative analysis of polyprenol content in WT, *TK,* and *QK* mutant plants grown in standard conditions or after 24 h of heat treatment. For each experimental point, leaves from at least five independent plants were pooled to form one biological replicate, with three such independent biological replicates (independently grown three batches of plants) for each experimental condition; shown are means and SDs. Statistically significant results (Student’s t-test) are indicated; * − *p*-value < 0.05. (D) HSFA1A and heat activate the expression of a *pCPT7:LUC* reporter in tobacco leaves. Shown is the light intensity of the luciferase (LUC) reporter expressed under the *CPT7* promoter in tobacco leaves either alone or together with the *HSFA1A* trans-activator. Leaf discs were cut from at least three individual leaves obtained from three individual plants. The results of a representative experiment are shown. (E) HSFA1A-HA occupancy at the *CPT7* locus assayed by ChIP-qPCR, before and after 1 h of heat treatment (38°C). Positions of the analyzed regions: upstream of the promoter (UP), in the promoter (P2, P3, and P4) and in the first intron (I1) of the *CPT7* DNA sequence, are indicated below. Values are shown as percent of input. For each experimental point, leaves from at least five independent plants were pooled to form one biological replicate, with three such independent biological replicates (plants grown in three separate batches) for each experimental condition.

Next we checked whether the absence of HSFA1s affects the accumulation of polyprenols. Consistent with the RT-qPCR analysis, the total amount of polyprenols was significantly decreased in both heat-stressed and non-stressed *QK* plants when compared to WT (Fig. 7C). Moreover, after heat stress, *TK* plants contained intermediate levels of polyprenols, relative to WT and *QK*. Again, these results show that HSFA1 transcription factors are partially redundant in regulating *CPT7* activity and that they are necessary for its proper function.

To further test the ability of HSFA1A to activate the expression of *CPT7*, we performed a transactivation assay using luciferase as a reporter. Tobacco leaves were transiently co-transformed with *pCPT7:LUC* and *35S:HSFA1A* constructs and the luminescence level of LUC was measured. The leaves co-transformed with both constructs displayed higher light intensity than control leaves transformed only with *pCPT7:LUC* (Fig. 7D), showing that HSFA1A can activate the *CPT7* promoter. Additionally, heat treatment of leaves transformed only with the reporter construct also increased the activity of luciferase, confirming that the *CPT7* promoter is responsive to heat stress, possibly with involvement of endogenous tobacco HSFs (Sanmiya et al, 2020) acting as expression activators. Finally, to verify if HSFA1A binds to the *CPT7* promoter and directly regulates *CPT7* expression, a ChIP experiment using a *35S:HSFA1A-HA* line was performed. Quantitative analysis of DNA precipitated with the anti-HA antibody showed marked enrichment of DNA sequences, located upstream of the start codon of the *CPT7* gene (Fig. 7E). Although these results are not statistically significant, when combined with the results of LUC assay, they strongly indicate a direct regulation of *CPT7* expression by HSFA1A.

Taken together, the results of genetic, biochemical and molecular experiments described above clearly indicate that expression of *CPT7* and consequently the biosynthetic route of polyprenols are directly regulated by HSFA1s, in particular by the HSFA1A transcription factor.

## Discussion

Heat stress is one of the major environmental hazards affecting plants in many ways. It causes tissue dehydration, protein denaturation, disruption of lipid membranes, and promotes the generation of reactive oxygen species. Numerous reports describe a pivotal function of lipids in heat stress response and management (e.g. Vigh et al, 1998; Mittler et al, 2012). Here, we show that polyisoprenoid lipids -polyprenols are involved in plant thermotolerance: the response to prolonged exposure to moderately high temperatures.

### Plastidial polyprenols, environmentally regulated metabolites, are critical for plant response to heat

The lack of plastidial polyprenols (Pren-9, -10 and -11) in developing seedlings of Arabidopsis causes severe hypersensitivity to prolonged exposure to the moderately high temperature stress. This demonstrates that these CPT7-derived polyprenols are essential for proper adaptation to elevated temperatures. Interestingly, CPT7 is specifically involved in a certain type of thermotolerance as *cpt7* plants were not affected by other, besides TMHT, HS conditions tested here. Thus, CPT7 contributes to the thermotolerance diversity observed for various HS-induced components (Yeh et al, 2012). Moreover, synthesis of polyprenols is considerably upregulated in response to heat stress in Arabidopsis leaves. Increased accumulation of polyprenols is preceded by the induction of the expression of the gene encoding CPT7, the sole enzyme responsible for the synthesis of these compounds. Interestingly, there is a significant time gap between the peak of *CPT7* mRNA level and the onset of heat-induced production of polyprenols, which suggests the involvement of posttranscriptional regulatory mechanisms that have not been identified so far.

In this report we show that the induction of *CPT7* expression and the accumulation of polyprenols depend on heat shock transcription factors belonging to the HSFA1 group. These master regulators of the heat stress response in Arabidopsis were shown to govern the expression of numerous downstream genes that are essential for adaptation to elevated temperature (Liu et al, 2011; Yoshida et al, 2011; Liu and Charng, 2013). The results of ChIP and the transactivation assay lead us to consider *CPT7* a direct target of HSFA1s. Interestingly, in *Physcomitrium patens* HSFA1s have recently been documented to function as regulators of the *HDS* gene encoding 1-hydroxy-2-methyl-2-(E)-butenyl-4-diphosphate synthase which catalyzes the formation of MEcPP (Pu et al, 2025). MEcPP is an intermediate of the MEP pathway, which in plants, together with the cytoplasmic MVA pathway, is a source of cellular isoprenoid precursors (Rodríguez-Concepción and Boronat, 2002). MEcPP has been reported to accumulate under oxidative stress in response to various stressors, including heat, and to function as a stress-signaling molecule (Perez-Gil et al, 2024). Since polyprenols accumulated in Arabidopsis leaves are almost exclusively synthesized via the MEP pathway (Lipko et al, 2023), HSFA1s seem to regulate polyprenol levels directly (via transcriptional regulation of *CPT7*) and indirectly (via modulation of the availability of CPT7 precursors).

To our knowledge, HSFA1s are the first documented transcription factors to regulate expression of any *CPT* in plants, despite several reports showing modulation of the expression of *CPTs* and polyisoprenoid biosynthesis in response to external cues. Studies on Arabidopsis hairy root cultures have shown that exogenously applied mono- and disaccharides and heavy metal ions as well as osmotic and oxidative stresses induce the expression of *CPT7* and affect that of other *CPTs* (Jozwiak et al, 2013; Jozwiak et al, 2017).It was also shown that light enhances the production of polyprenols (Pren-9 to -12) in the leaves of *Tilia x euchlora* trees (Milewska-Hendel et al, 2017). Moreover, the content of polyprenols in the leaves of trees and shrubs is affected by light conditions and changes throughout the vegetation season (Bajda et al, 2005). It should also be noted that polyprenols of various chain-lengths are present in all plant species tested, scattered across numerous botanical families (Swiezewska et al, 1994; Chouda and Jankowski, 2005). This shows that the presence of polyprenols is evolutionarily conserved and underlines their biological relevance. Finally, in this study we show that these lipids act as mediators of plant adaptation to elevated temperature by affecting the photosynthetic performance.

### Polyprenols affect photosynthetic performance of chloroplasts

Contrary to a previous report by Akhtar et al, (2017), our measurements of neither steady state levels of PSII operating efficiency nor the steady state photochemical quenching (qL) and non-photochemical quenching (NPQ) in *cpt7* and *CPT7-OE* plants, when compared to WT plants, revealed significant changes under control (22°C) conditions in mature plants. We performed additional experiments to identify the origin of the discrepancy between our data and the literature. Since in Akhtar et al, (2017) work, the age and growing conditions of the analyzed plants were not specified, we performed a thorough analysis of the photosynthetic performance of WT and *cpt7* plants, testing plants growing on various media, in different light regimes and of a different age (Suppl. Fig. S16). Our results clearly indicated that *cpt7* mutant photosynthetic performance at control temperature is strongly plant age dependent, which explains the difference between our current and previously published results and implies that the biological functions of polyprenols are strongly influenced by environmental conditions and plant age. Longer high-temperature exposure significantly influenced photosynthetic parameters in the *cpt7* mutant, both by generally decreasing PSII performance and by altering the pattern and intensity of NPQ activation.

We found that polyprenols affect the organization of protein complexes that was registered in model multibilayers (FLIM). The observed effects are most likely related to the ability of polyprenol to regulate protein incorporation efficiency through a finely tuned mechanism dependent on their concentration. Interestingly, changes in photosynthetic complex organization observed between WT and *cpt7* plants under non-stressed conditions are not related to changes in the levels of the main photosynthetic proteins (Suppl. Fig. S5).

In addition, polyprenol levels remained strongly elevated several days after heat treatment, suggesting their putative role as effectors of heat stress memory (Charng et al, 2023). This intriguing possibility deserves further studies.

In summary, plastidial polyprenols, classified as specialized metabolites involved in plant response to environmental stimuli, appear to be essential for plants’ responses to elevated temperature. Our results provide evidence that polyprenols are not only fine-tuning agents that help plants adapt to changing environmental conditions but also important constituents of the thylakoid lipid matrix modulating membrane fluidity and photosynthetic performance. Furthermore, polyprenols influence the incorporation of proteins into lipid bilayers – this was demonstrated in the present study for the LHCII complex, using a biomimetic system (lipid multilayers). Moreover, we identified a correlation between polyprenol content and plastoglobuli architecture, pointing to a possible specific role for this membrane compartment in polyprenol synthesis/turnover. These findings provide new insights into the physiological functions of polyisoprenoids in plant cells and highlight the need for further research into the functions of polyisoprenoid accumulation, which is observed in the tissues of all eukaryotes under pathological conditions or in response to environmental stress (Swiezewska and Danikiewicz, 2005; Weremczuk and Swiezewska, 2025). The results presented in this report give premise for better understanding of plastidial biology and, possibly, for novel biotechnological approaches to obtaining plant varieties that could cope with ongoing climate changes.

## Author Contributions

D.B., Ł.K., R.M., L.S., W.I.G., Y.-y.C. and E.S. designed the research. D.B., Ł.K., R.M., M.Z.-Ł., A.W., L.S., K.S., R.W.-S., R.L., M.J.-R., A.K.-M., Ł.M., P.L.-L., Y.-Y.S., A.O. and M.R. performed the experiments. K.S.-T., H.-C.L., Y.-y.C. and R.A. provided unique materials and tools. D.B., Ł.K., R.M., W.I.G., Y.-y.C. and E.S. analyzed the data. D.B., R.M., Ł.K., W.I.G. and E.S. wrote the manuscript.

The author(s) responsible for distribution of materials integral to the findings presented in this article in accordance with the policy described in the Instructions for Authors (https://academic.oup.com/plcell/pages/General-Instructions) are: Łucja Kowalewska and Ewa Swiezewska.

## Supplementary Material

Supplementary material is available at ….

## Acknowledgements

Authors are grateful to Dr Marta Hoffman for help with manuscript preparation and editing and to Yu-Yen Shen for conducting the preliminary analysis of the heat tolerance of plant seedlings. We acknowledge the use of the infrastructure developed under the project NEBI – National Research Center for Imaging in the Biological and Biomedical Sciences, POIR.04.02.00-00-C004/19, co-financed through the European Regional Development Fund (ERDF) in the frame of Smart Growth Operational Programme 2014-2020 (Measure 4.2 Development of modern research infrastructure of the science sector). T.E.M. studies were performed in the Laboratory of Electron Microscopy of the Nencki Institute, supported by the project financed by the Minister of Education and Science based on contract No 2022/WK/05 (Polish Euro-BioImaging Node “Advanced Light Microscopy Node Poland”). Glycomic analyses were carried out at the CDT-CARD Centre of the Jagiellonian University Medical College, with the use of research infrastructure cofinanced by the Smart Growth Operational Programme POIR 4.2., project no. POIR.04.02.00-00-D023/20.

## Data availability statement

The data underlying this article are available in the article and in its online supplementary material.

