## Supplemental Figures S1- S16 for "HSFA1-mediated polyprenol accumulation affects thylakoid membrane organization and plant tolerance to prolonged heat stress"

**for**

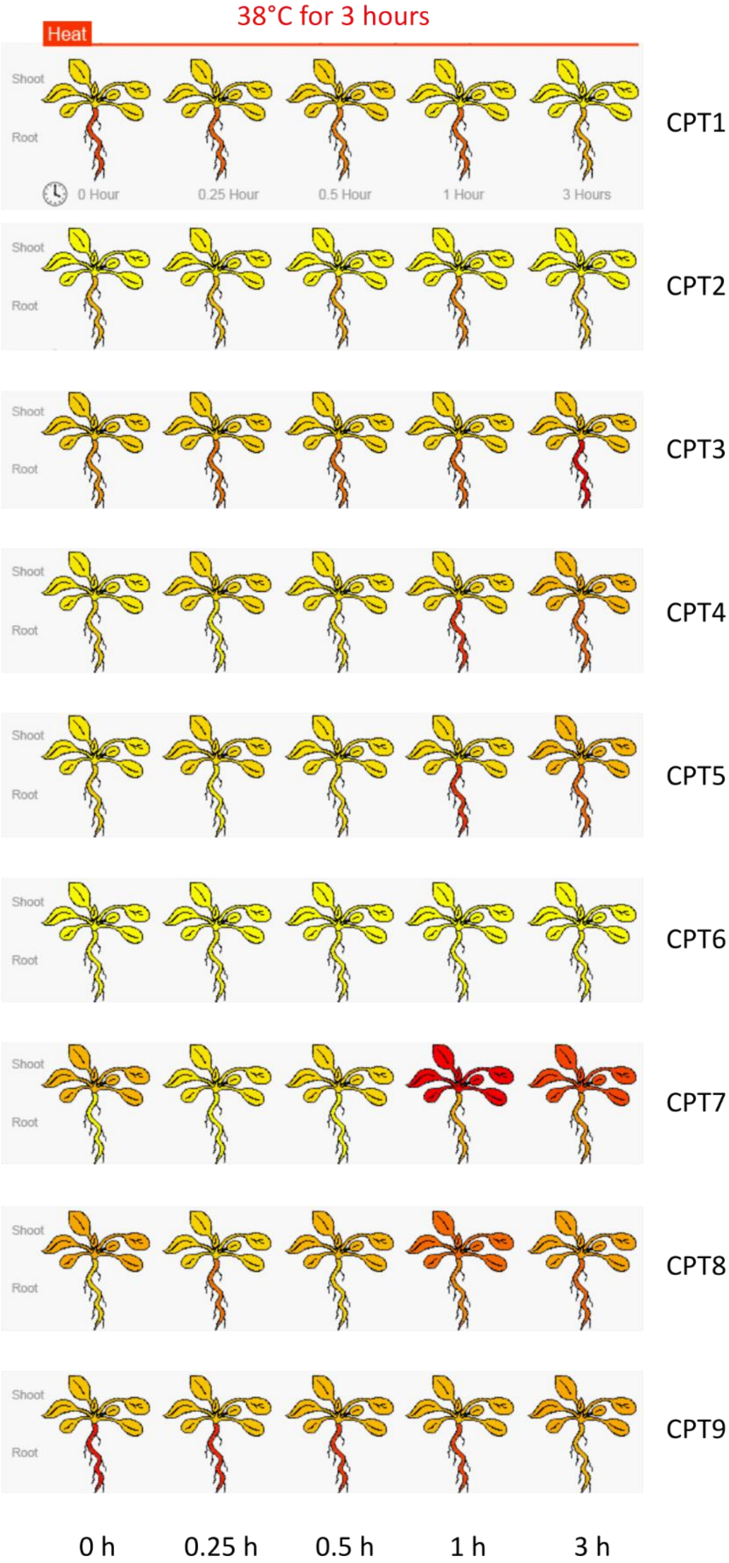


**Figure S1. Expression profile of CPTs in Arabidopsis tissues.**
Representation of mRNA levels of Arabidopsis *CPTs* in non-stressed (column most to the left) and heat-stressed plants (38℃ for 3 hours) (Arabidopsis eFP Browser at http://bar.utoronto.ca). (Supports Figure 1).

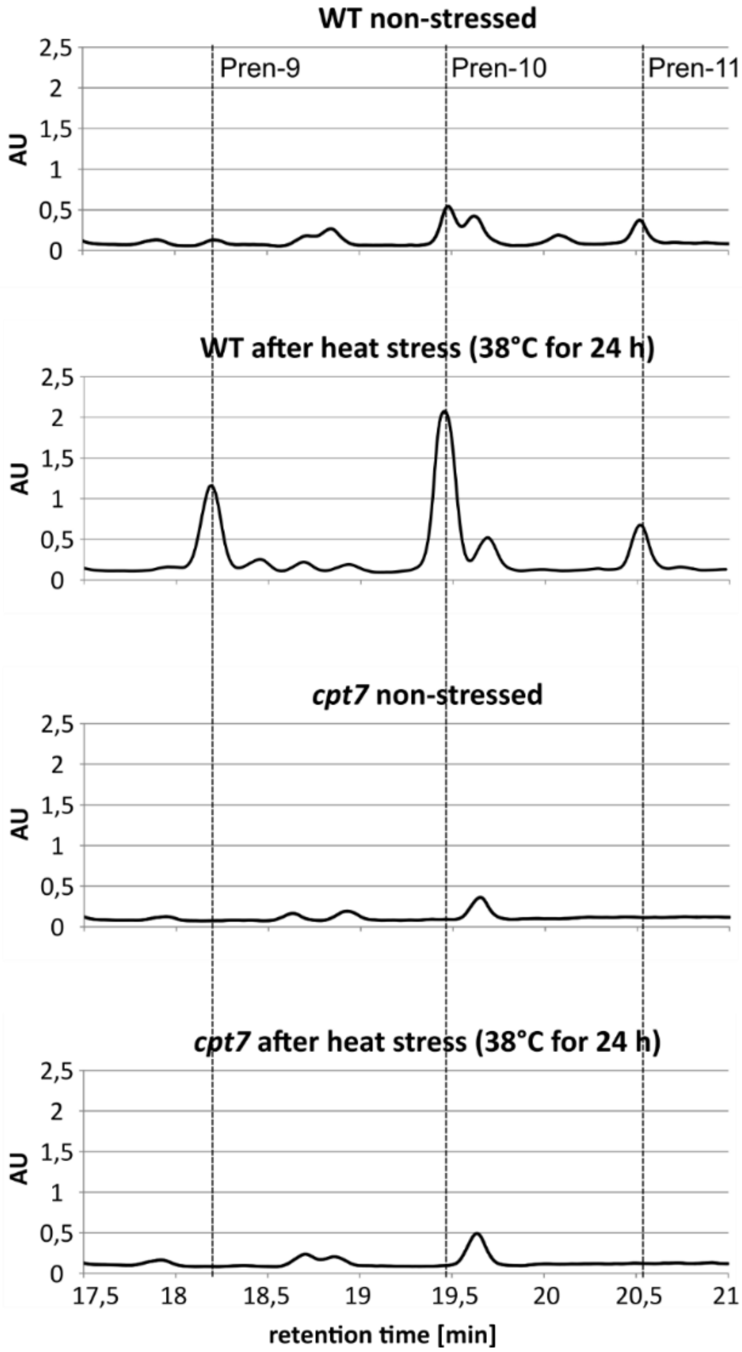


**Figure S2. Profile of polyprenols of WT and *cpt7* plants subjected to heat treatment.**

Representative HPLC/UV chromatograms of polyprenols isolated from WT and *cpt7* plants: before (non-stressed) and after 24 h of heat treatment (38°C). Rosette leaves of 3-week-old plants were used. (Supports Figure 1).

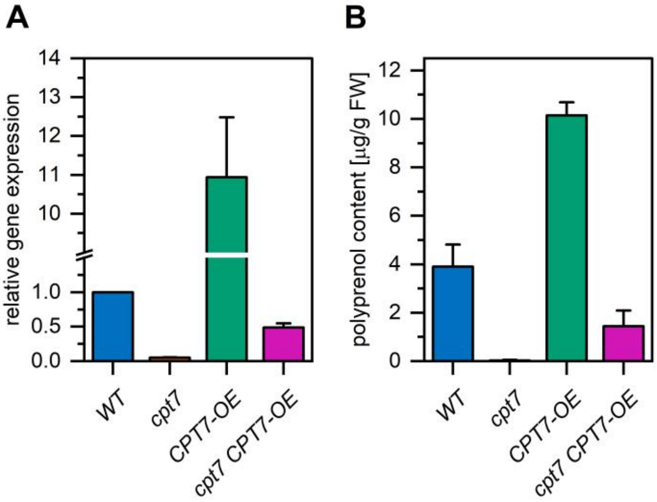


**Figure S3. *CPT7* transcript level and polyprenol content in WT, *cpt7*, *CPT7-OE,* and *cpt7 CPT7-OE* plants.**

*CPT7* transcript level (A) and polyprenol (Pren 9-11) content (B) in leaves of 3-week-old Arabidopsis WT, *cpt7*, *cpt7 CPT7-OE,* and *CPT7-OE* plants grown at standard growth conditions. Expression levels are relative to *PP2AA3* and further normalized to WT. The data are means and SDs from no less than three biological replicates (leaves from at least five independent plants were pooled to form a single biological replicate, with three such independent biological replicates collected for each experimental condition). (Supports Figure 1).

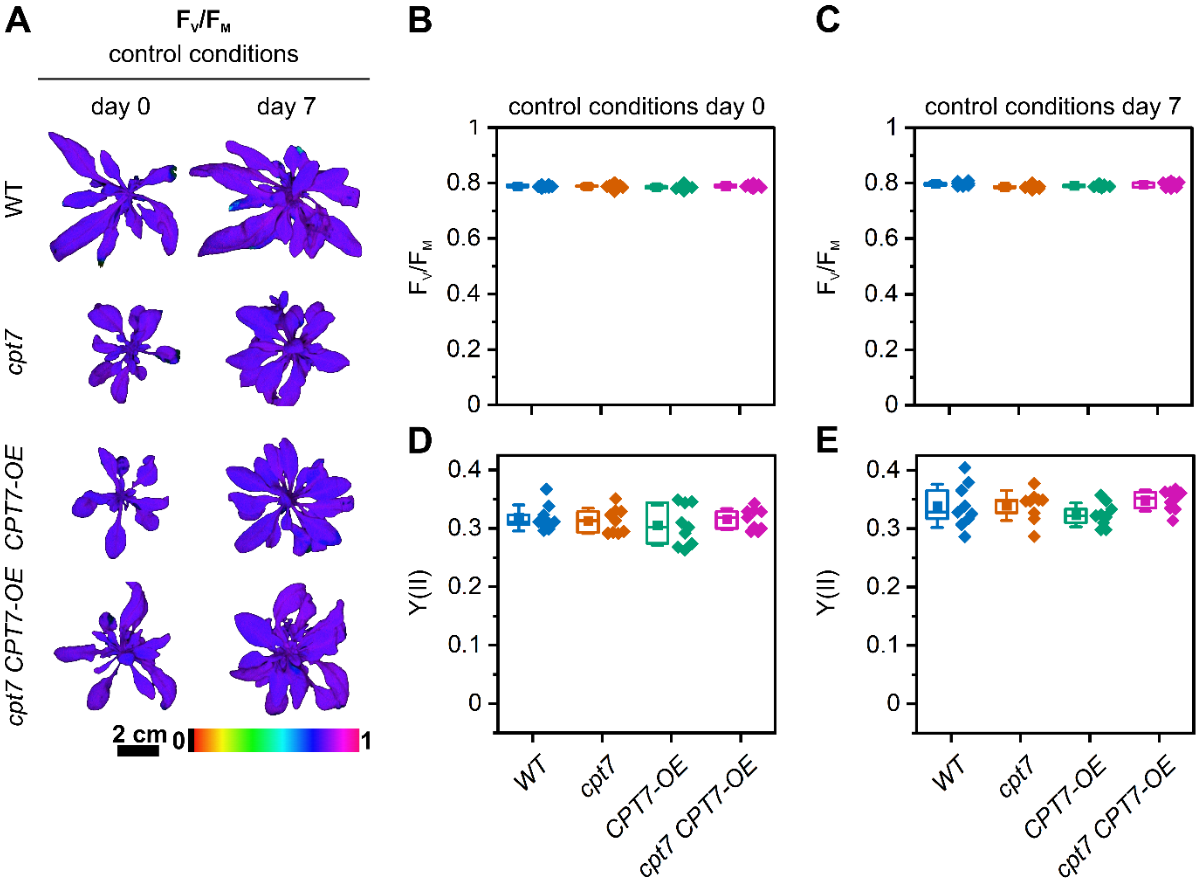


**Figure S4. Photosynthetic efficiency in 3 week-old WT, *cpt7*, *CPT7-OE*, and *cpt7 CPT7-OE* plants grown in control conditions (22°C).**

(A); Visualization of $F_V/F_M$ parameter values on exemplary rosettes; (B-C); $F_V/F_M$ parameter values obtained at the beginning and end of control experiment; (D-E); Y(II) parameter values obtained at the beginning and end control experiment; for box plots (B-E) the bottom and top of each box represent 25 and 75 percentile, respectively, the whiskers denotes SD, every point visible at the right side of each box represents individual measurement, results marked with an asterisk on the top of the box differ significantly from WT ($p < 0.05$, Levene’s test for variance homogeneity , subsequently one-way ANOVA with Tukey post hoc test, $n = 9$; three leaves from three different plants). (Supports Figure 2).

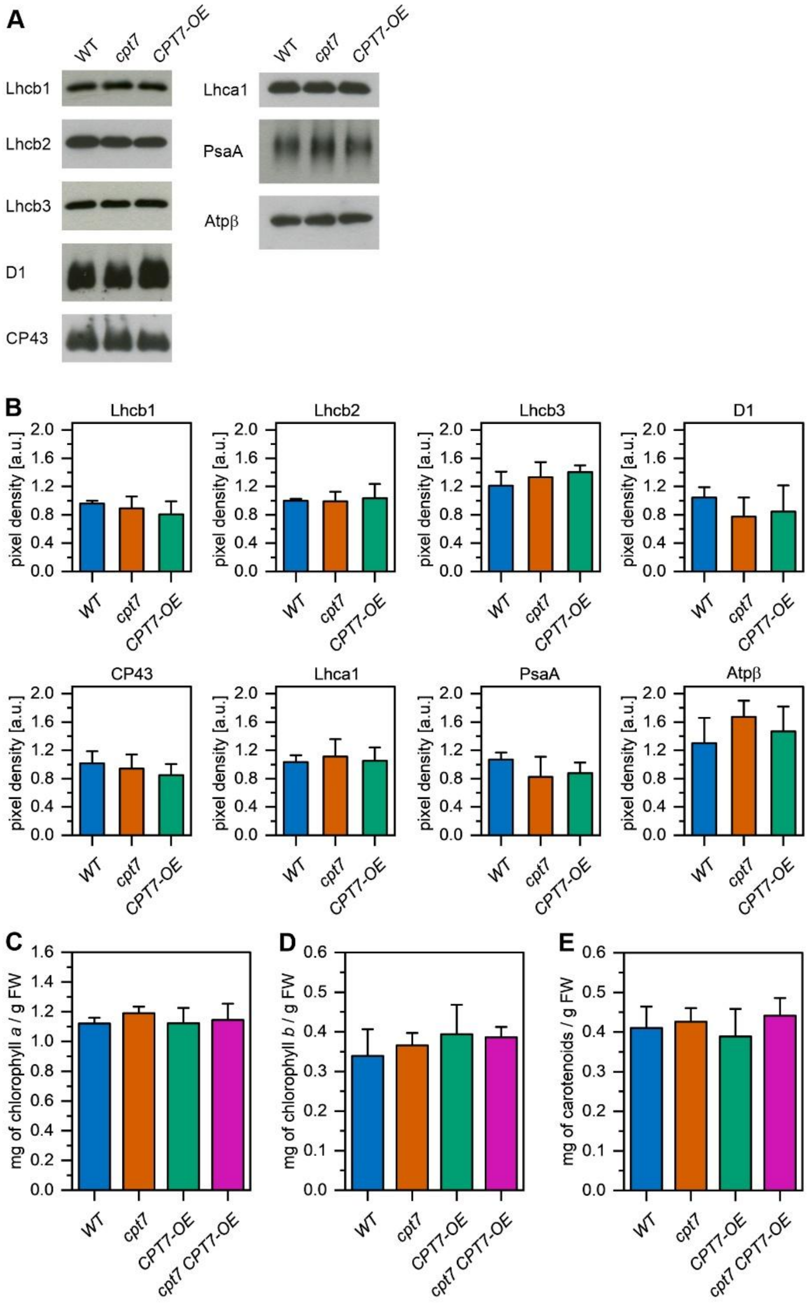


**Figure S5**. **Photosynthetic protein, chlorophyll, and carotenoid levels in WT, *cpt7*, *CPT7-OE,* and *cpt7 CPT7-OE* plants.**

(A); Representative Western blots for selected photosynthetic proteins detected in isolated thylakoids of 3-week-old Arabidopsis WT, *cpt7*, and *CPT7-OE* plants grown at standard growth conditions. (B); densitometric analysis for immunodetection showcased on panel A; samples were equalized to the same amount of chlorophyll. The data are means and SDs from three biological replicates. No statistically significant differences were found between the studied variants (one-way ANOVA; $p = 0.05$). (C-E); spectroscopic quantification of chlorophyll *a* (C), chlorophyll *b* (D), and total carotenoids (E) in samples extracted from WT, *cpt7*, *CPT7-OE,* and *cpt7 CPT7-OE* plants. The data are means and SDs from three biological replicates (thylakoids isolated from three independent plant batches). No statistically significant differences were found between the studied variants. (Supports Figure 3).

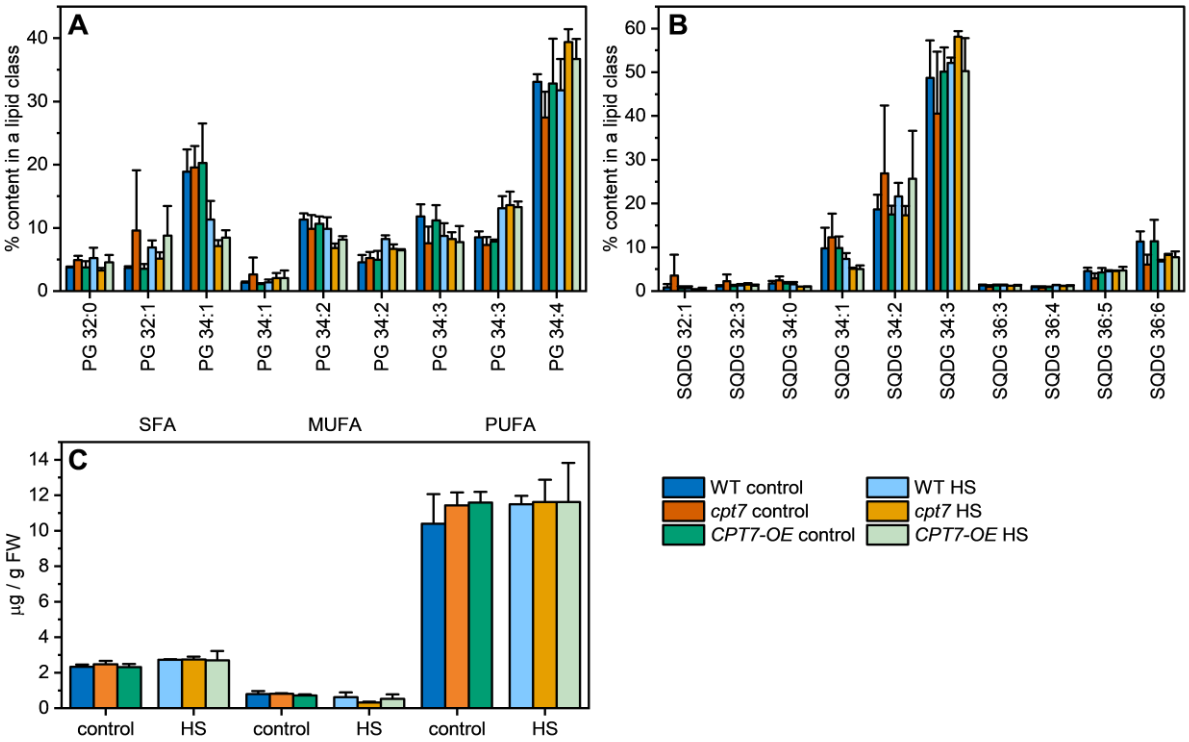


**Figure S6. Effect of heat stress (48 h at 38°C) on the content of selected lipids of WT, *cpt7,* and *CPT7-OE* plants.**

(A-B) Relative content of phosphatidylglycerol (PG) and sulfoquinovosyldiacylglycerol (SQDG) species in thylakoids and (C) content of saturated (SFA), monounsaturated (MUFA) and polyunsaturated (PUFA) fatty acids in the Arabidopsis leaves, see Supplemental methods for details. Shown are means and SDs from at least two biological replicates (plants grown in at least two independent batches, leaves from five plants were combined to form a single biological replicate). Statistical analysis for panels A and B is provided in Table S1, statistical analysis for panel C was performed using Student’s t-test and no statistically significant results were noted. (Supports Figure 3).

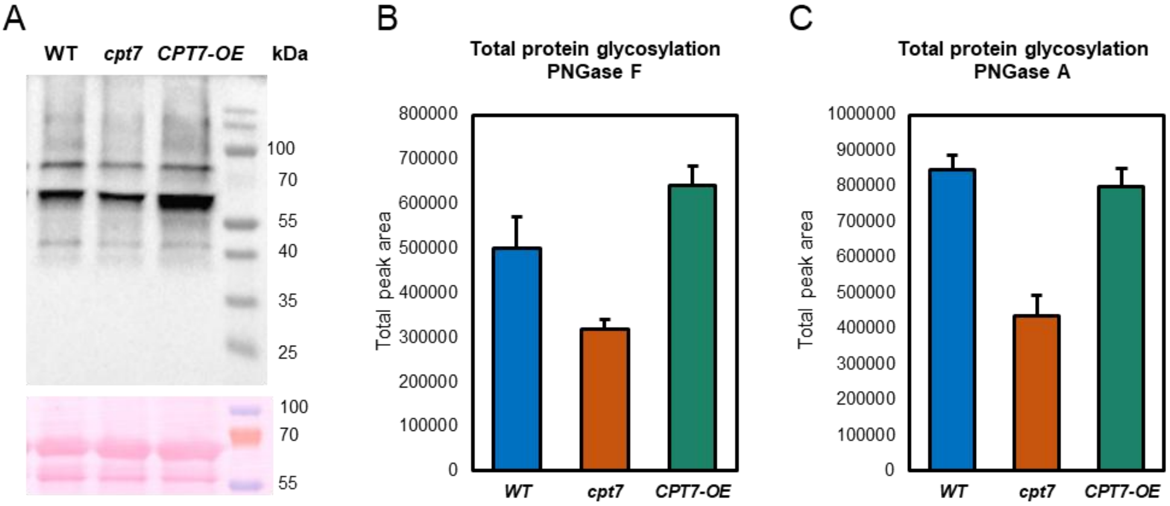


**Figure S7. Protein glycosylation in Arabidopsis chloroplasts.**
For analysis, proteins isolated from chloroplasts of 3-week-old WT, *cpt7,* or *CPT7-OE* plants were used. (A) Concanavalin A staining of total chloroplast protein extracts (upper panel); Ponceau S staining (bottom panel) was used as a loading control, the experiment was performed in three biological replicates (independent plant batches), representative results are shown. (B-C) Total content of glycan moieties released from chloroplast proteins with the use of PNGase F (B) and PNGase A (C) as deglycosylation agents. The sum of peak areas corresponding to identified glycans was normalized to protein content. Means and SDs from three biological replicates (plants grown in three separate batches, n=3), are shown; statistical analysis (Student’s t-test) revealed no statistically significant differences. (Supports Figure 3).

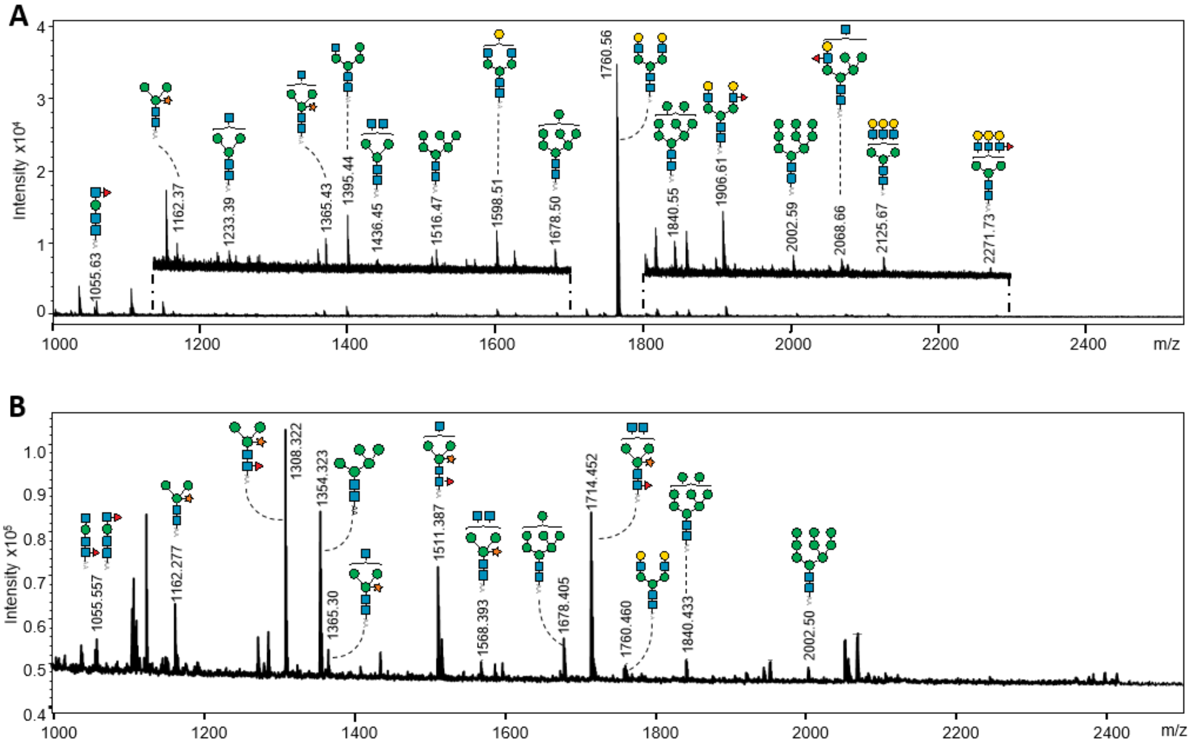


**Figure S8. MALDI-TOF-MS analysis of anthranilic acid-labeled *N*-glycans released from chloroplast glycoproteins of wild-type Arabidopsis with the use of PNGase F (A) and PNGase A (B) as deglycosylation agents.**

2-AA-labeled *N*-glycans were analyzed in negative-ion reflectron mode. The composition of the structures is based on the *m/z* values and on common knowledge of glycobiology. The major signals are annotated (in some cases, structural isomers might occur). A representative MALDI-TOF-MS spectra are shown. The pictograms used for monosaccharides are: red triangle, fucose; yellow circle, galactose; green circle, mannose; blue square, *N*-acetylglucosamine; orange star, xylose. (Supports Figure 3).

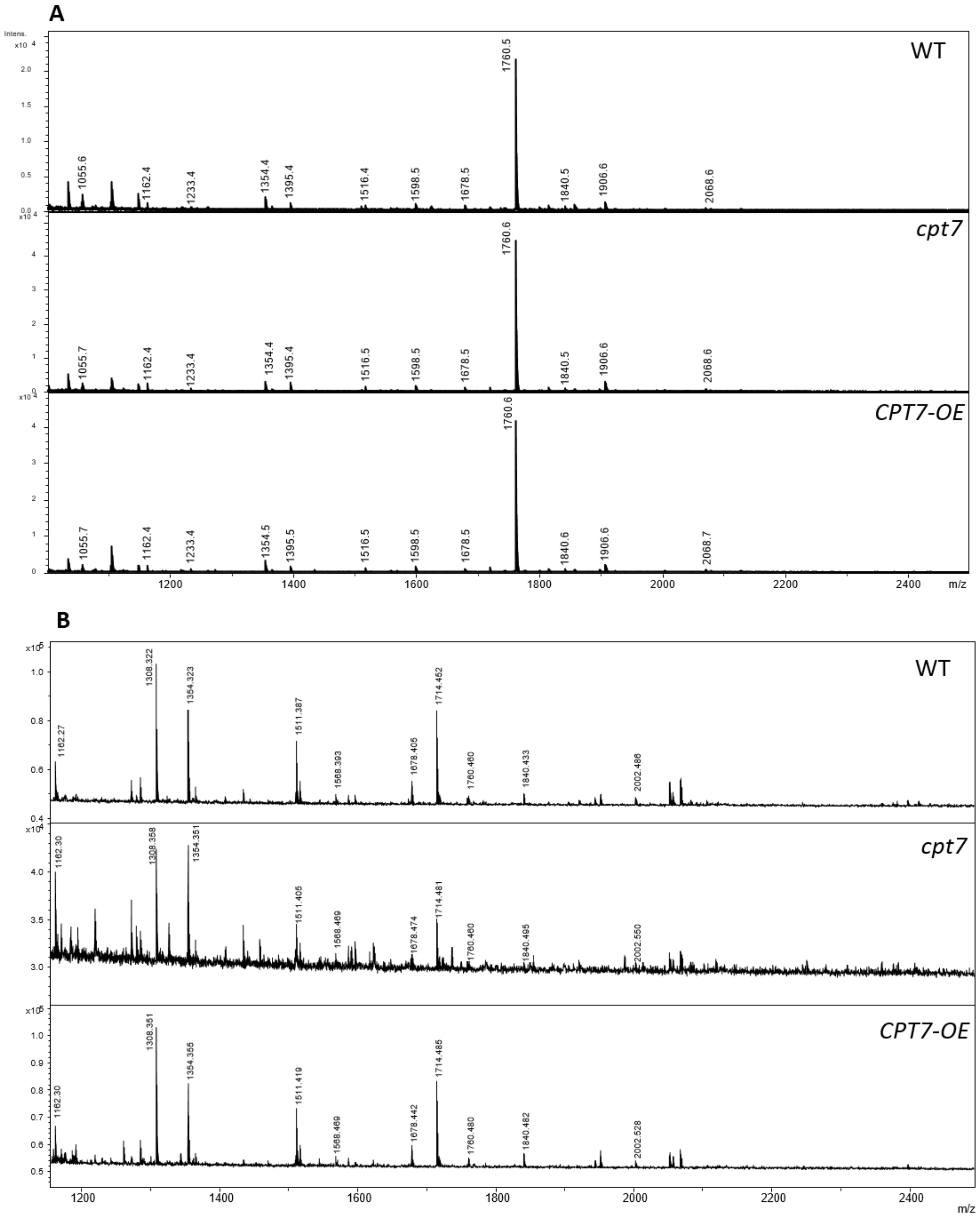


**Figure S9. MALDI-ToF-MS characterization of *N*-glycans derived from chloroplast glycoproteins isolated from WT, *cpt7,* or *CPT7-OE* plants with the use of PNGase F (A) and PNGase A (B) as deglycosylation agents.**

2-AA-labeled *N*-glycans were analyzed in negative-ionization mode. For structural assignment the *m/z* values together with common knowledge of glycobiology were used. Representative MALDI-TOF-MS spectra are shown. (Supports Figure 3).

### Commentary notes to Figures S7 – S9, and Table S2

Besides thylakoids a certain fraction of plastidial polyprenols is located in the envelopes (Akhtar et al, 2017). Moreover, some proteins present in chloroplasts, such as ATP synthase δ subunit and chlorophyllase (www.uniprot.org), are known to undergo glycosylation that precedes their import into plastids. Thus, using glycosylated proteins as a gauge, we wanted to verify whether the absence of polyprenols affects the pool of plastidial proteins. Characterization of *cpt7* and *CPT7-OE* plants revealed that disturbances in polyprenol levels affect the glycosylation status of chloroplast proteins. Staining of chloroplast protein extracts with the carbohydrate-binding lectin Concanavalin A revealed a protein band migrating at approx. 60 kDa that apparently produced a stronger signal in lines containing higher levels of polyprenols (*CPT7-OE*) than in the WT line (Fig. S7). Conversely, this signal was weaker in the *cpt7* mutant. To confirm this observation, glycan moieties were excised from chloroplast proteins with the use of PNGase A or PNGase F, which cleave-off all plant *N*-glycans with or without core alpha 1-3 linked fucose, respectively, and subsequently analyzed using HPLC and MALDI-ToF-MS. Structural characterization of the released *N*-glycans with MALDI-ToF mass spectrometry revealed the presence of 21 individual glycan species for the PNGase F-treated fraction (Table S2) and 13 individual glycan structures for PNGase A-treated fraction (Table S2). For PNGase F deglycosylation the major signal was detected at *m/z* 1760.6 – it corresponds to a diantennary complex structure with terminal galactose residues (Hex5HexNAc4-AA; Fig. S8). Additionally, structures with a single xylose residue, characteristic for plant glycans (Kaneko et al, 2016), were detected at *m/z* 1162.3 (Hex3HexNAc2Pen1-AA) and *m/z* 1365.4 (Hex3HexNAc3Pen1-AA). For PNGase A-treated samples, the major signals correspond to plant-specific alpha1-3 fucosylated diantennary structures substituted with xylose residues (Hex3HexNAc2Pen1dHex1-AA at *m/z* 1308.3, Hex3HexNAc3Pen1dHex1-AA at *m/z* 1511.4 and Hex3HexNAc4Pen1dHex1-AA at *m/z* 1714.4; Figure S8). Although the glycomic profiles of WT, *cpt7* and *CPT7-OE* lines were similar (Fig. S9; Table S2), quantitative differences between the tested lines were noted. This data might suggest that the lack of polyprenols in plastids affects to some extent the plastidial pool of glycosylated proteins but the role of polyprenols in this process deserves further studies.

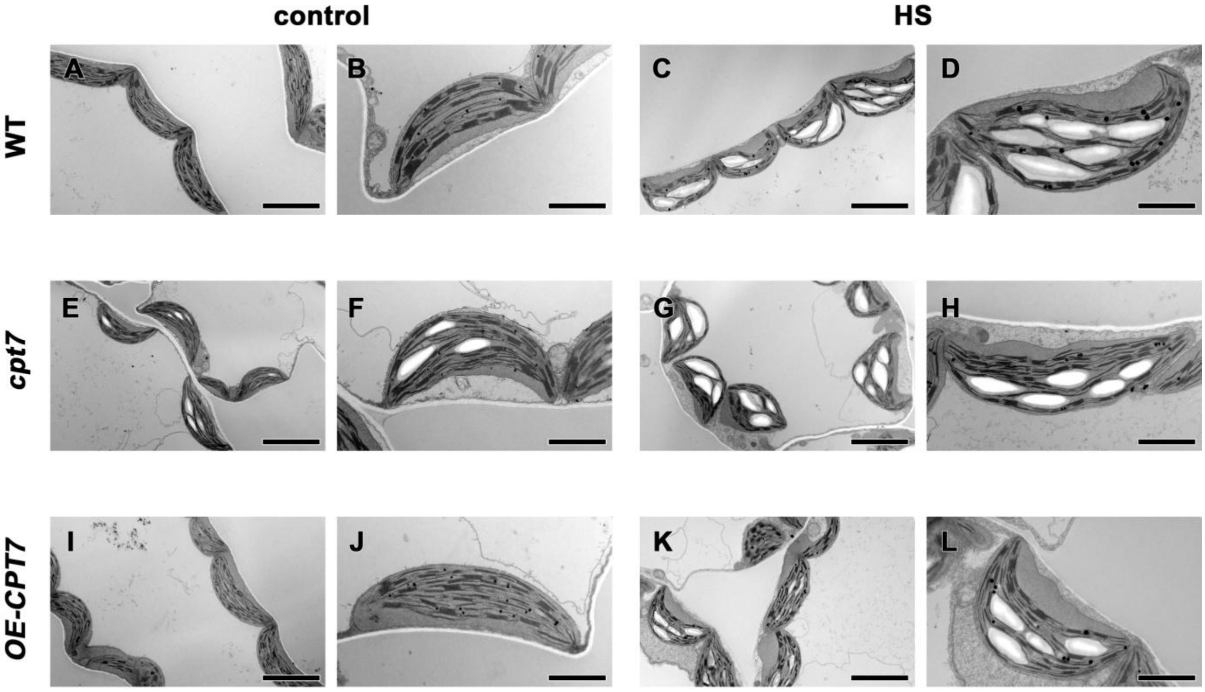


**Figure S10. Transmission electron microscopy analysis of chloroplasts in WT, *cpt7*, and *CPT7-OE* plants grown in control and heat stress (24 h at 38°C) conditions.**

Electron micrographs of mesophyll chloroplasts of WT (A-D), *cpt7* (E-H) and *CPT7-OE* (I-L) Arabidopsis plants grown in control (left panels) or HS (24h at 38°C; right panels) conditions. Pairs of TEM micrographs show a partial cell view (A, C, E, G, I, K; scale bar = 5 µm) and a single chloroplast (B, D, F, H J, L; scale bar = 2 µm) obtained from the same particular experimental variant. The experiment was performed in two biological replicates (independent plant batches). Representative results are shown. (Supports Figure 4).

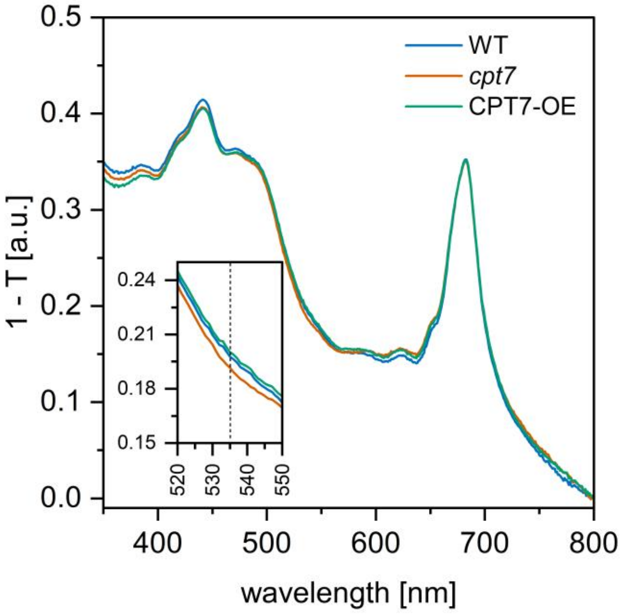


**Figure S11. Thylakoid absorption spectra.**
Room temperature absorption spectra of thylakoids isolated from WT, *cpt7*, and *CPT7-OE* plants. Absorption values were converted to 1-T and normalized to the equal area under the spectrum. Representative spectra are shown; the experiment was performed in two biological replicates (independent plant batches). (Supports Figure 5).

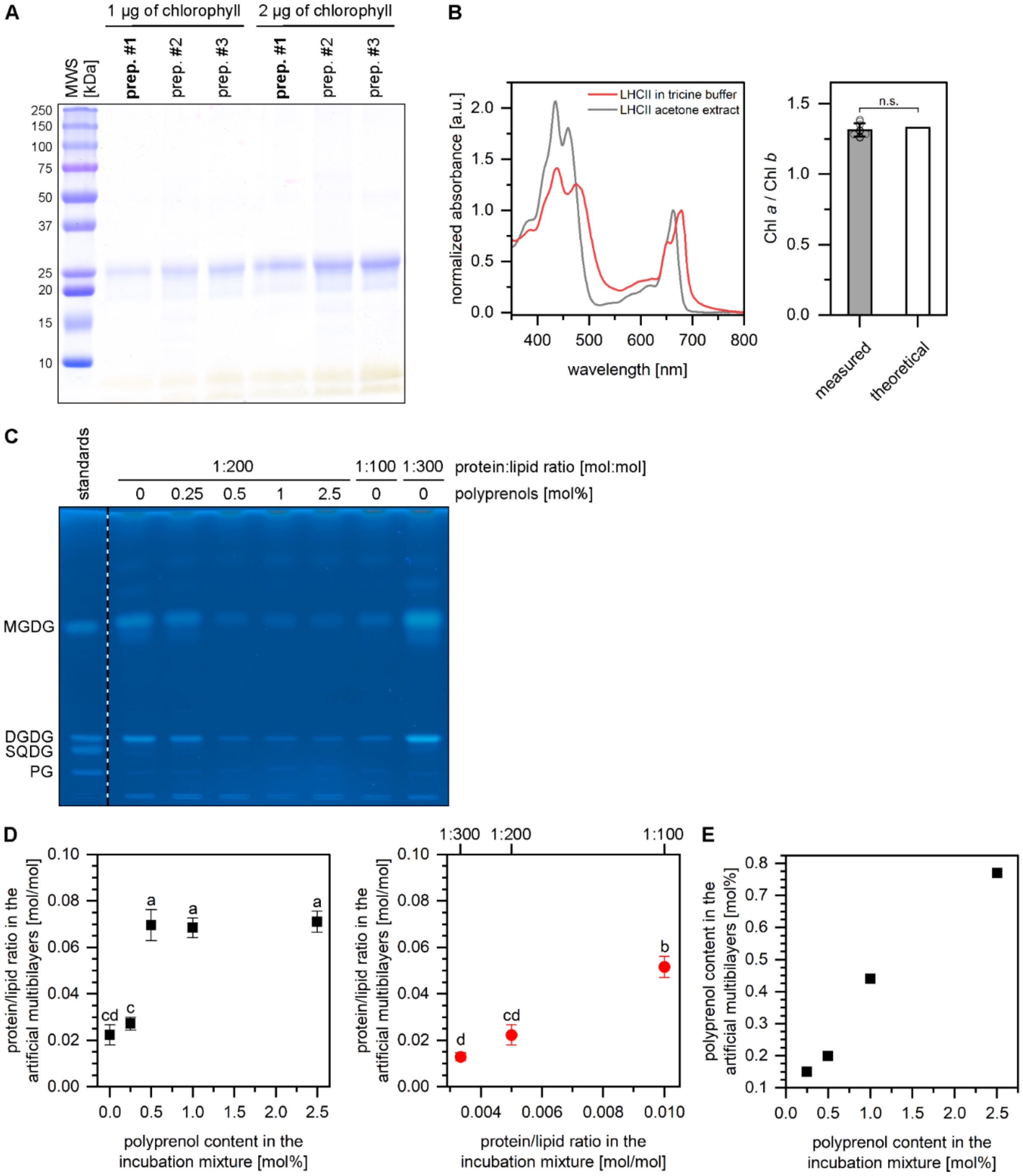


**Figure S12**. **Characterization of LHCII preparations and artificial multibilayers.**
A - SDS-PAGE gel analysis of purity of three independent LHCII (~ 25 kDa band) preparations. Prep. #1 was selected for further analysis. B - Normalized to Qy band absorption spectra of prep. #1 LHCII in a Tricine buffer and acetone extract of LHCII prep. #1 (left); Chl a / Chl b ratio ($n = 9$; independent extractions from selected LHCII preparation) was calculated from absorption spectra of acetone extracts and compared with the theoretical ratio value (t-test; p-value = 0.23). Analysis confirmed good purity and quality of prep. #1. C - HP-TLC analysis of lipid extracts from multibilayers; samples were equalized to the same LHCII amount, i.e., the same LHCII content; representative plate is shown. D - calculated protein/galactolipid ratio (based on C) in

all variants of the obtained multibilayers; note that the calculated values are presented with respect to polyprenol content (left) or protein/galactolipid ratio (right) in the incubation mixture. In Figure S12D, protein/galactolipid ratio is referred to as the protein/lipid ratio. Different letters indicate significant differences ($p < 0.05$, Levene’s test for variance homogeneity, subsequently one-way ANOVA with Tukey post hoc test, $n = 4$; 2 independent extractions from two multiblayer preparations). E - polyprenol content in multibilayers with respect to the polyprenol content in the incubation mixture ($n = 1$). (Supports Figure 5).

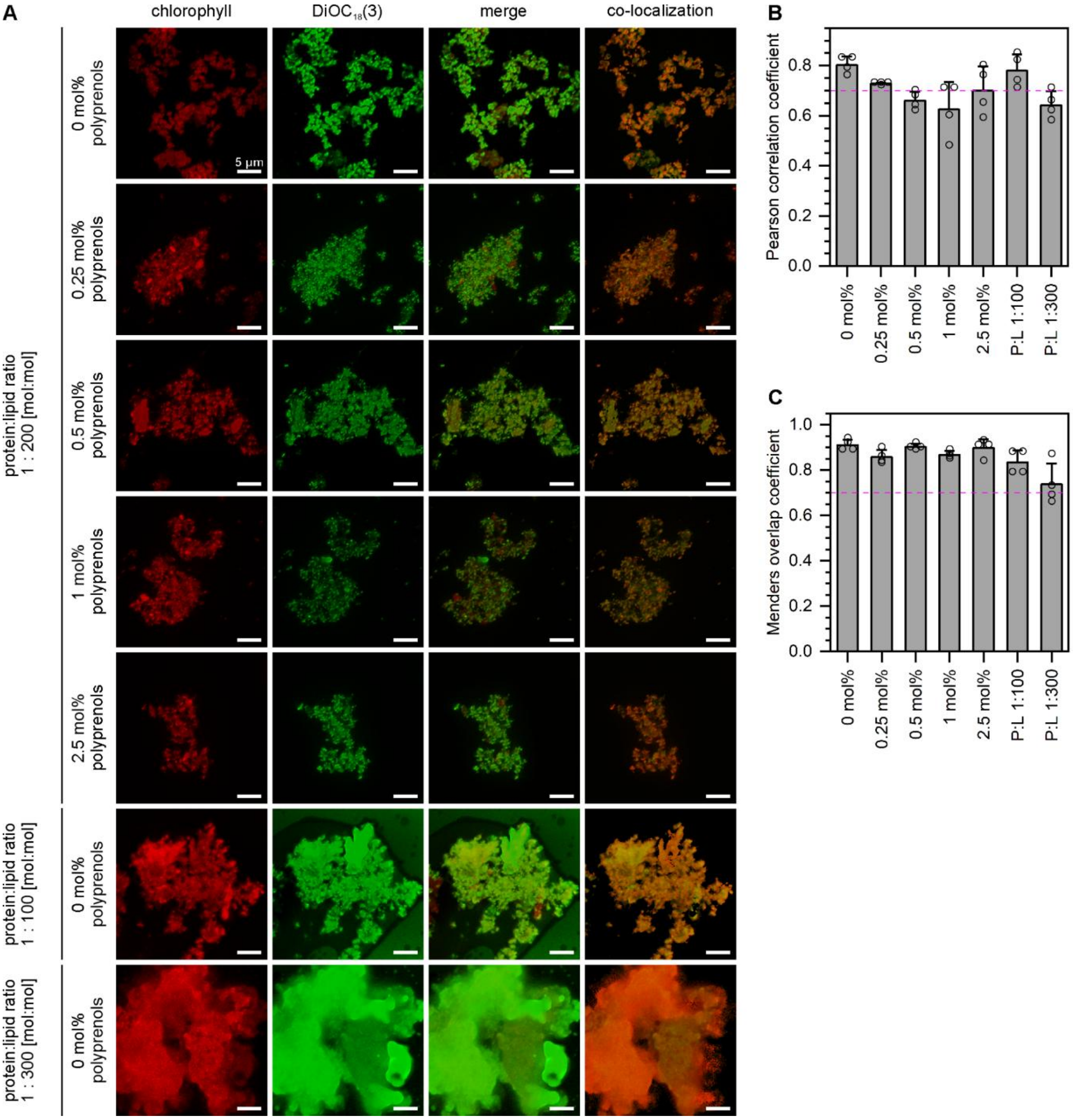


**Figure S13. Visualization of artificial multibilayers.**
Confocal laser scanning microscopy images of multibilayers stained with DiOC18(3) membrane lipid dye. The first two columns present the maximal projection of a deconvolved stack of a multibilayer sample in the red (LHCII, em 662-737 nm) and green (lipid membranes, em 500-550 nm) channels. The next two columns show a simple merge of the two recorded channels (left) and co-localization analysis (right) performed using AutoQuant X3 software. B-C - Pearson correlation (B) and Menders overlap (C) coefficients calculated for the entire stack (n = 4; four independent images from randomly chosen multibilayer preparation). The coefficient values are not significantly less than 0.7 (t-test, p-value = 0.05). Bar = 5 µm. (Supports Figure 5).

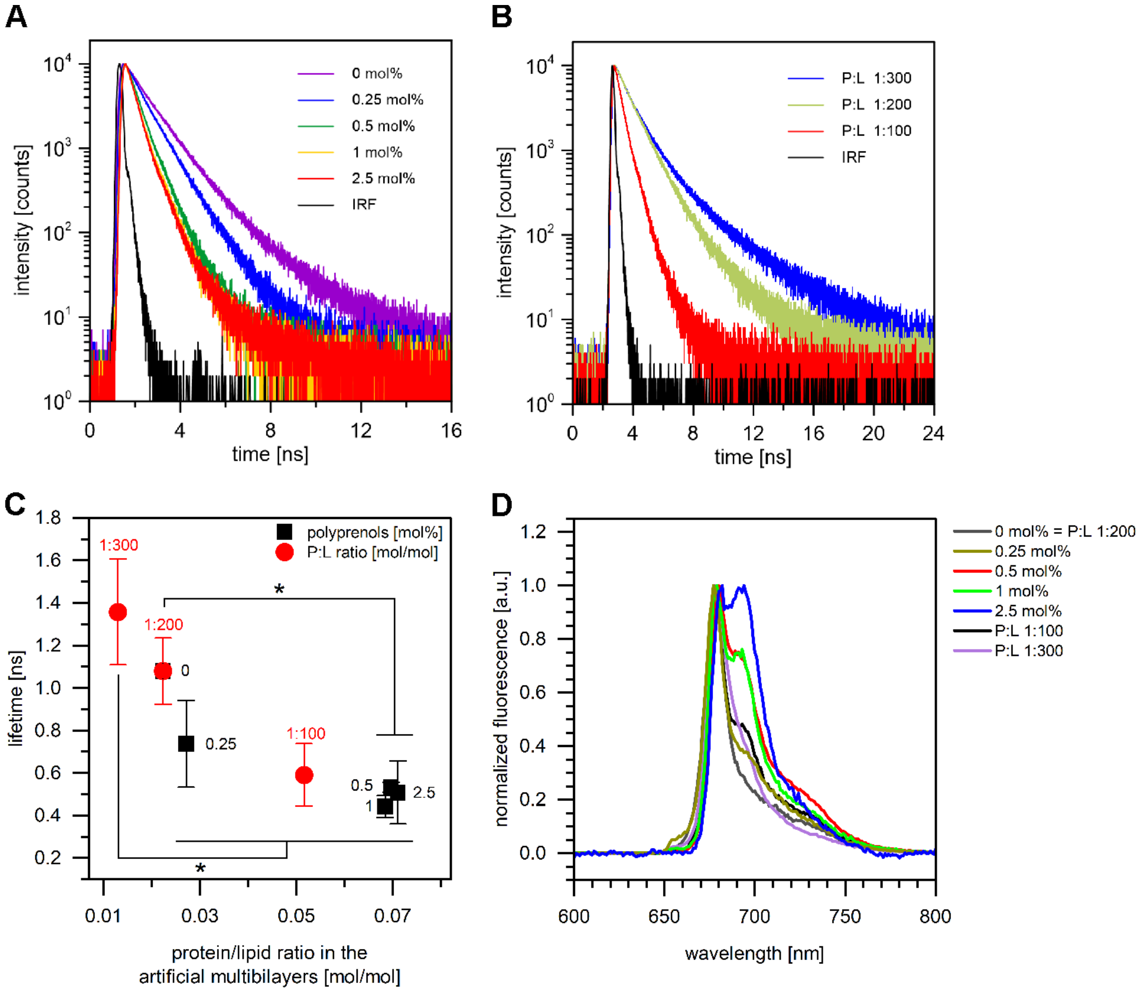


**Figure S14**. **Fluorescence properties of artificial multibilayers.**

A-B - Fluorescence decay kinetics of LHCII in galactolipid multibilayers. Fluorescence decays were recorded in time-correlated single-photon counting (TCSPC) mode up to $10^4$ counts in the peak channel. A - LHCII multibilayers containing 0, 0.25, 0.5, 1 and 2.5 mol% polyprenols relative to total lipid (see legend). B - LHCII multibilayers at protein-to-galactolipid (P:L) molar ratios of 1:300, 1:200 and 1:100. Black traces, instrument response functions (IRF; FWHM 74 ps). Decays were fitted by iterative reconvolution with the measured IRF, yielding reduced $\chi^2$ values close to 1 (data not shown). Fluorescence decay accelerates with increasing polyprenol content and with increasing LHCII density. C - Amplitude-averaged fluorescence lifetimes recorded by time-correlated single-photon counting. Asterisks indicate significant differences ($p < 0.05$, Levene’s test for variance homogeneity, subsequently one-way ANOVA with Tukey post hoc test, n = 2-3, independent multibilayer preparations). D - Low-temperature (80 K) fluorescence emission spectra (ex 470 nm) of multibilayers; spectra are normalized to the maximal value; representative spectrum for each variant is shown. (Supports Figure 5).

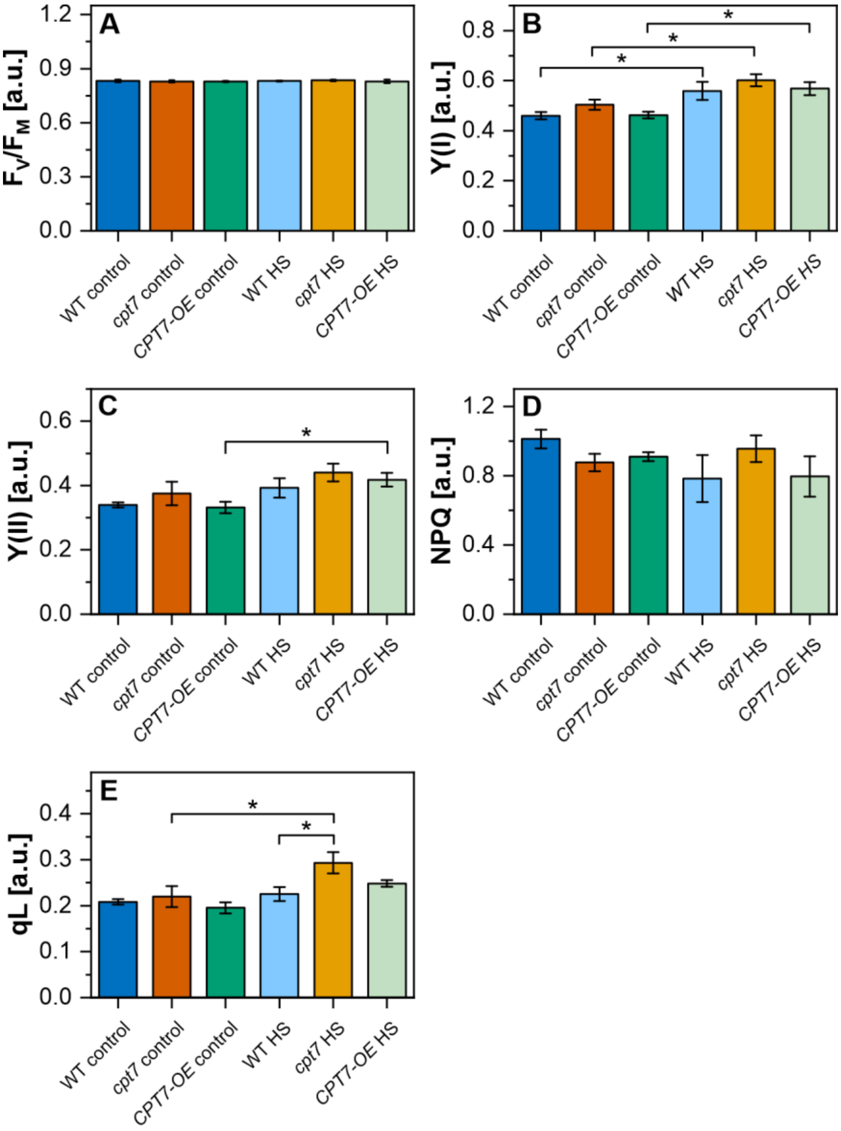


**Figure S15. Photosynthetic parameters of WT, *cpt7*, and *CPT7-OE* plants grown in control or heat stress (24 h at 38°C) conditions.**

(A); $F_V/F_M$, (B); Y(I), (C); Y(II), (D); NPQ and (E); qL measured in steady-state light conditions. Means and SDs from three biological replicates (individual rosettes) are shown. Asterisks indicate significant differences ($p < 0.05$, Levene’s test for variance homogeneity, subsequently one-way ANOVA with Tukey post hoc test, $n = 6$ panel A, $n = 3$ panels B-E). (Supports Figure 6).

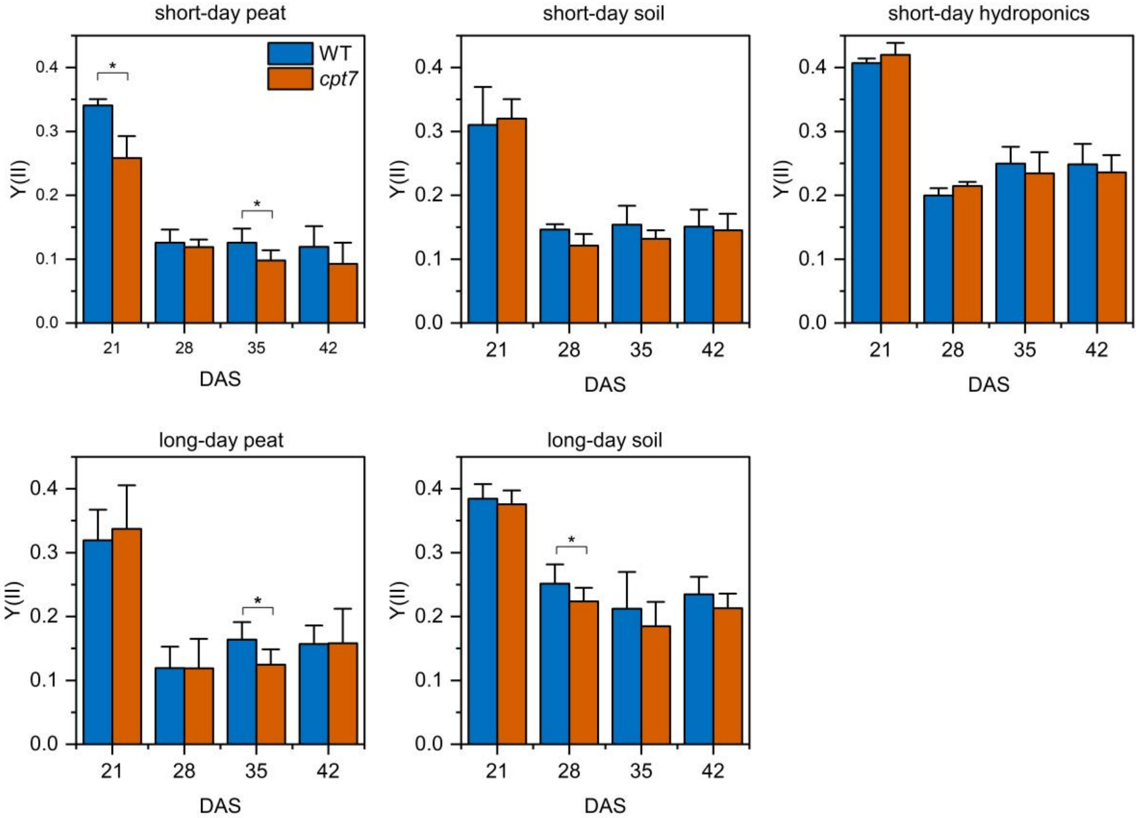


**Figure S16. Steady-state Y(II) values measured in wild-type (WT) and *cpt7* plants grown under various conditions.**

Y(II) was measured using a PAM imaging system on selected days after sowing (21, 28, 35, and 45 DAS) in plants grown under different substrate and light conditions (A–E). (A) Plants grown in an 8 h light/16 h dark (short-day) photoperiod in peat pellets; (B) plants grown under short-day conditions in soil; (C) plants grown under short-day conditions in hydroponic culture; (D) plants grown in a 16 h light/8 h dark (long-day) photoperiod in peat pellets; (E) plants grown under long-day conditions in soil. Growth conditions and plant ages were selected to replicate the experimental setup of Akhtar et al., (2017), in which a lower Y(II) value was reported for the *cpt7* mutant relative to wild-type Arabidopsis - a difference not observed in our experiments reported in this work. Note that for 21-day-old plants, the actinic light intensity used during measurements was lower (80 μmol photons $m^{-2}$ $s^{-1}$) than in subsequent time points (280 μmol photons $m^{-2}$ $s^{-1}$), owing to the fragile nature of young seedlings. Data represent means ± SD of three biological replicates (individual rosettes). Asterisks indicate significant differences ($p < 0.05$, Levene’s test for variance homogeneity, subsequently one-way ANOVA with Tukey post hoc test, n-3-12). (Supports Discussion).

### References to Supplementary figures


Kaneko K, Takamatsu T, Inomata T, Oikawa K, Itoh K, Hirose K, Amano M, Nishimura SI, Toyooka K, Matsuoka K, Pozueta-Romero J, Mitsui T (2016) N-Glycomic and microscopic subcellular localization analyses of NPP1, 2 and 6 strongly indicate that trans-Golgi compartments participate in the Golgi to plastid traffic of nucleotide pyrophosphatase/phosphodiesterases in rice. Plant Cell Physiol. Aug;57(8):1610-28
